# Multi-omic characterization of the glycoprotein component in hagfish defensive slime

**DOI:** 10.64898/2026.12.15.774304

**Authors:** Elizabeth G. Plender, Katherine M. Munson, Philip C. Dishuck, Andrew Lowe, Marcelo Ayllon, Kendra Hoekzema, Kaleb Ducharme, Sergei Shalygin, Stephanie Archer-Hartmann, Parastoo Azadi, Jeramiah J. Smith, David C. Plachetzki, Evan E. Eichler, Douglas S. Fudge

**Author notes:** Correspondence to: Douglas S. Fudge, Ph.D. Schmid College of Science and Technology Chapman University, Keck Center for Science and Engineering, Room 265 1 University Drive, Orange, CA 92866.

## Abstract

Hagfish slime is a defensive secretion that expands rapidly in seawater and derives its unique biophysical properties from keratin-like thread proteins and a mucous-like fraction. Although the mucous component has been presumed to contain mucins, its molecular identity has never been formally confirmed. Here we combine long-read genome assembly, transcriptomics, and glycoproteomics to resolve the identity of hagfish slime mucin. We generate a chromosome-scale genome assembly for the Pacific hagfish (*Eptatretus stoutii*) using PacBio HiFi, ultra-long Oxford Nanopore, and Hi-C sequencing and reveal an upregulated mucin in the slime gland relative to skin. This mucin is in a syntenic cluster of three mucin genes in both *E. stoutii* and *M. limosa*, a species from the other major hagfish genus. Phylogenetic reconstruction of the vertebrate secreted mucin gene families reveals that the slime gland-specific mucin belongs to the *MUC19* lineage. Glycoproteomic analysis confirms that this mucin, named MUC19Φ, is the predominant glycoprotein in hagfish slime and features extensive glycan diversity similar to what is seen in human secreted mucins. These findings resolve the molecular identity of hagfish slime mucous and reveal how an ancestral vertebrate mucin gene was co-opted to support an extreme defensive phenotype.

## INTRODUCTION

Hagfishes, along with the lampreys, are one of only two extant lineages of jawless fishes (*1*). Both groups belong to the phylogenetic clade Cyclostomata and represent an early branchpoint in vertebrate evolution (*1*). The hagfish lifestyle involves a low-metabolic rate scavenging existence on the seafloor that is supported by a suite of behavioral and morphological traits (*2*). Their unusual body plan, characterized by loose-skin and a reduced vertebral column, helps them survive attacks by predatory sharks (*3*), burrow into soft marine sediments (*4*), and tie their bodies in knots. This third behavior has been linked with predator escape, predation, scavenging, and removal of their own defensive slime (*5*). Of these many distinctive traits, hagfishes are perhaps best known for their ability to produce large volumes of gill-clogging, fiber-reinforced slime when they are attacked (*6*).

Hagfish slime possesses several properties that distinguish it from other mucous secretions in the animal kingdom. In addition to harboring a mucosal fraction, the slime contains silk-like keratin protein threads that impart impressive strength to this biomaterial (*7*). The slime is incredibly dilute, comprising as little as 0.02 g/L of mucus by dry weight, yet also exceptionally soft, behaving like a fluid at low strains while remaining cohesive enough to support its own weight (*8*). Even at these low concentrations, hagfish slime is remarkably effective at clogging, indicating that the slime likely evolved to thwart attacks from predators through gill-clogging. The mechanisms by which the slime can expand several thousand-fold in volume within 400 milliseconds of contact with seawater remains poorly understood (*9*).

The thread proteins in hagfish defensive slime and the genes that encode them have been extensively characterized as keratins (*10*, *11*); however, the proteins that make up the mucosal fraction of this biomaterial have remained understudied. Salo et al. (*12*) reported the amino acid composition of the mucous component and found unusually high proline, valine, and threonine content, a composition consistent with mucin-like glycoproteins. They also measured carbohydrate abundances and found galactose, N-acetylneuraminic acid, N-acetylgalactosamine, and N-acetylglucosamine in the mucosal fraction, all of which are characteristic of mucin O-glycans. Despite these findings, they found that hagfish mucus showed minimal staining by periodic acid-Schiff (PAS, a histochemical method for detecting glycoproteins) and had an overall carbohydrate content of only 12%, contrary to what is typically observed in mucins (*13*). Nonetheless, these molecules have been referred to as “mucins” in the literature without further experimental confirmation and comparison to known vertebrate secreted mucins.

Mucins are broadly divided into two structural classes called the secreted and transmembrane mucins (*14*). While secreted mucins feature von Willebrand D-domains and cysteine-rich domains (CysD) that mediate multimerization, transmembrane mucins are typically anchored to the surface of epithelial cells and feature domains involved in proteolytic processing and signaling, such as SEA and EGF-like domains (*15*). Despite these structural differences, both mucin classes share a central variable number tandem repeat (VNTR) domain rich in serine, threonine, and proline residues that serve as the primary sites of O-glycosylation (*13*). Complete genomic characterization of mucin genes has historically been difficult because of limitations in short-read based alignment to mucin VNTRs and the inability to assemble the entire genes.

Recent advances in long-read sequencing and *de novo* genome assembly have enabled population-scale comparisons of mucin VNTR variability in humans and some primates (*16*, *17*), but comparable analyses remain lacking for most other vertebrate species.

Here, we use an integrative multi-omics approach that combines genome assembly, transcriptomics, and glycoproteomics to identify and characterize the predominant mucin in hagfish slime. Central to this effort is the production of a long read, *de novo* genome assembly of the Pacific hagfish (*Eptatretus stoutii*), a species that has not previously been sequenced.

Because mucins contain large, repetitive VNTR domains that are poorly resolved with short read sequencing, we leverage both PacBio HiFi and ultra-long ONT to deeply annotate mucin loci in this species and compare them to syntenic sequences in *Myxine limosa* (*18*), a species representing the other major hagfish genus. We also reconstruct the phylogenetic history of the vertebrate secreted mucin gene families to consider the evolutionary origins of the slime mucin. Together, these findings resolve a long-standing question about the molecular identity of hagfish slime mucus and provide new insights into a mucin that has been co-opted into an extraordinary evolutionary innovation.

## RESULTS

### Eptatretus stoutii genome assembly

Of the 93 hagfish species that have been identified (*19*), only a limited number have been sequenced, including *Myxine limosa (*formerly *Myxine glutinosa*) (*18*, *20*), *Eptatretus atami* (*1*), and *Eptatretus burgeri* (*21, 22*). *M. limosa* is endemic to the Western Atlantic Ocean, while *E. atami* and *E. burgeri* are found predominantly in the Northwest Pacific. We sequenced an individual from *Eptatretus stoutii*, more commonly known as the Pacific hagfish, to sample diversity from the Eastern Pacific and because the defensive slime of this species has been extensively studied (*6*). Consistent with the assemblies for *M. limosa*, *E. atami,* and *E. burgeri*, we preferentially sequenced germline cells from *E. stoutii* because hagfish undergo both chromatin diminution and chromosome elimination during somatic cell differentiation (*23*). Previous hagfish assemblies used testis as the source of germ cells; however, we have found that sexually mature *E. stoutii* males are rarely encountered in the wild and the species has never been bred in captivity. We therefore used ovary tissue from a sexually mature female, with the resulting tissue likely containing a mixture of both germline and somatic cells, as ovaries contain follicular and stromal cells that are difficult to avoid during tissue collection (*24*).

The three previously noted hagfish genomes were constructed with different sequencing strategies. *E. burgeri* was assembled using short reads only (*21*), *E. atami* was assembled with Illumina data scaffolded with PacBio continuous long reads (CLR)(*1*), and *M. limosa* was assembled using a combination of PacBio High-Fidelity (HiFi) and Hi-C sequencing (*18*). For *E. stoutii*, we expanded upon these methodologies by combining PacBio HiFi’s long read accuracy with ultra-long Oxford Nanopore (UL-ONT) sequencing for initial scaffolding, followed by Hi-C for chromosomal-scale scaffolding.

HiFi sequencing was initially performed across two SMRT cells from a single DNA extraction, yielding 54.2 Gbp (90.5% Q30) and 45.8 Gbp (89.7% Q30), respectively (100 Gbp total, table S1). Unlike vertebrate genomes that typically yield ∼90 Gbp per flow cell (*25*), these sequencing data featured ∼44% lower yield (mean of 50 Gbp per cell). We suspected this reduced sequencing efficiency was due to contamination from unidentified polysaccharides or proteins co-precipitated with the DNA. We consequently re-extracted DNA using a method developed for mucopolysaccharide-rich mollusk tissues (*26*) and sequenced on an additional SMRT cell. This second extraction had decreased per-cell yield (40.8 Gbp, ∼55% lower yield) but featured modestly improved read quality (91.7% Q30). Across the three SMRT cells, HiFi sequencing yielded 140.8 Gbp of data (7,160,247 reads, N50 19.7 kbp, 90.6% Q30), all of which was incorporated into the genome assembly.

UL-ONT sequencing was performed across eight flow cells, generating a combined 24.4 Gbp of raw data (708,692 reads, read N50 of 215 kbp) with low quality (7.7% Q30; table S1). Following QC, only 84,610 reads and 3.25 Gbp of data remained (11.9% of total reads), with these reads harboring markedly improved base quality (55.0% Q30) but reduced read N50 (65 kbp; table S2). This indicated that filtering preferentially retained shorter, higher-quality reads. While we initially targeted for ∼30X genome coverage from UL-ONT sequencing, only ∼1.3X was incorporated into the genome assembly for scaffolding. This again likely reflected DNA contamination from coprecipitated metabolite secretions that interfered with sequencing (*27*). Two Hi-C libraries were sequenced, generating ∼380 million and ∼345 million raw read pairs, respectively, for a combined yield of ∼210 Gbp. Read quality was high across both runs, with 87.2-91.3% of reads passing Q30 (table S1).

The three filtered sequencing datasets (PacBio HiFi, UL-ONT, and Hi-C) were combined into a genome assembly using hifiasm (*28*), with HiFi reads providing the primary assembly backbone, UL-ONT reads improving contiguity, and Hi-C data supporting haplotype phasing. To improve contiguity, the assembler was run with parameters requesting that four pseudo-haplotypes (allowing for potentially distinct maternal and paternal, germline and somatic components) be collapsed into a single primary assembly using the four sub-assemblies for scaffolding. This initial primary assembly was then scaffolded into chromosomal-scale groups using the Hi-C data with HapHiC (*29*). The final scaffolded *E. stoutii* assembly was ∼2.5 Gbp, a size which is comparable to the other sequenced *Eptatretus* species and is notably smaller than that of *M. limosa* (∼3.8 Gbp, Fig. 1A). Among the four hagfish assemblies, *E. stoutii* had the lowest number of contigs before scaffolding (n = 3,856), the fewest additional contigs that did not scaffold into a major chromosome (n = 596), and the highest contig N50 (∼1.4 Mbp). The *E. stoutii* assembly is scaffolded into 17 major chromosomes (named groups 1 through 17) and is consistent with the expected somatic karyotype for the genus from *E. atami* (*1*) (Fig. 1B). The additional contigs that did not integrate into the chromosomal scaffolds likely represent either unscaffolded components of the somatic genome or subchromosomal fragments of germline restricted chromosomes, similar to those found in the *M. limosa* assembly.

**Fig. 1.**
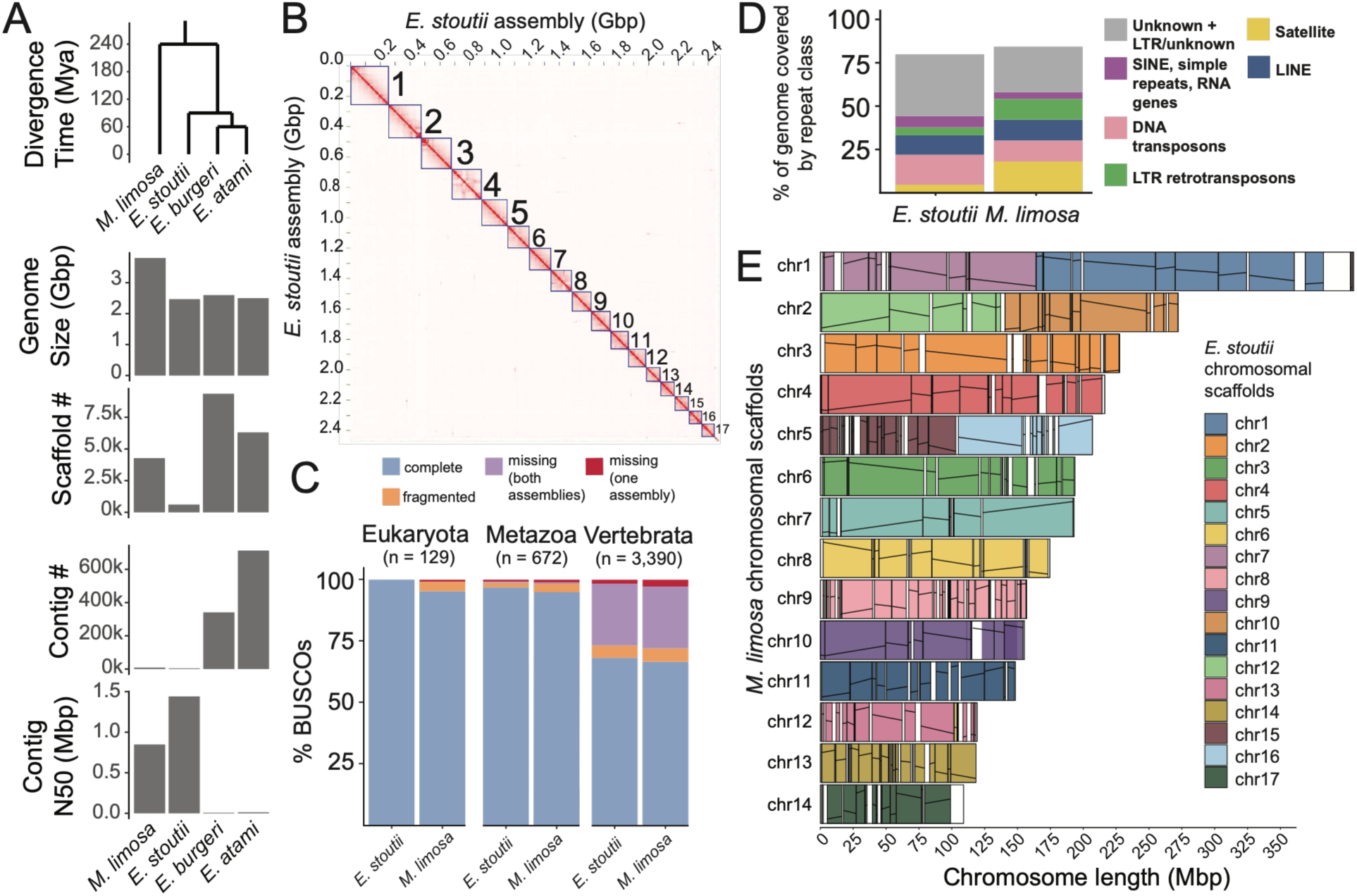
Pacific hagfish (*E. stoutii*) genome assembly quality and synteny. **(A)** Phylogenetic schematic of three hagfish species with publicly available genome assemblies relative to the species sequenced in this study (*E. stoutii*). Bar charts show comparative assembly statistics, including genome size (Gbp), number of scaffolds, number of contigs, and contig N50 (kbp). **(B)** Chromatin contact map of the *E. stoutii* genome assembly aligned to itself, showing 17 chromosomal scaffolds along the diagonal. Additional sequences beyond the 17 major scaffolds potentially represent portions of germline-restricted chromosomes. **(C)** BUSCO estimates (from compleasm) of gene copies present in the *M. limosa* versus *E. stoutii* assemblies for the eukaryota, metazoa, and vertebrata BUSCO gene lists. Complete genes include both single and duplicate copy annotations. **(D)** Percent of *E. stoutii* and *M. limosa* assemblies annotated as specific repeat classes. **(E)** Synteny plot of *E. stoutii* chromosomes projected onto the *M. limosa* 14 chromosomal ideograms. Vertical lines connect syntenic regions between the two assemblies, white gaps represent unaligned regions, and anti-diagonal lines represent inversions.

We assessed our *E. stoutii* assembly’s accuracy and completeness using Merqury (*30*), a tool which builds a k-mer database from raw sequencing reads and finds inconsistencies in k-mer frequencies within the assembly. When including alternate contigs, the assembly had a consensus quality value (QV) of 58.9 (∼1 error per megabase) and an estimated k-mer completeness of 98.0%. Because the reads used for this assessment were the same PacBio HiFi reads used to build the assembly (rather than using an orthogonal sequencing technology like short reads), the QV may be overestimated. The primary assembly (not alternative contigs) had a slightly higher QV (59.7) and a lower estimated k-mer completeness of 84.3%, indicating there are high levels of heterozygosity in the sequenced individual. The primary assembly plus alternate contigs exceed the quality thresholds proposed for vertebrate reference genomes by the Vertebrate Genomes project (QV > 50, > 95% k-mer completeness) (*25*).

### *E. stoutii* assembly comparison to other sequenced hagfish species

*M. limosa* and *E. stoutii* represent the two major hagfish genera and are the most contiguous of the available assemblies, having both been generated using comparable input data (PacBio HiFi and Hi-C). We prioritized these two assemblies for further detailed biological comparisons and used BUSCO(*31*) to evaluate the assemblies against conserved gene sets from the eukaryotic, metazoan, and vertebrate lineages (Fig. 1C, table S3). Both assemblies showed nearly complete coverage of the eukaryotic and metazoan sets, with *E. stoutii* reaching 100% completeness for the former. The *E. stoutii* assembly showed modestly lower fragmentation and missingness than *M. limosa* for the metazoan set (1.9% and 1.2% for *E. stoutii*, respectively, and 3.4% and 1.6% for *M. limosa*). In contrast, both assemblies showed lower but comparable completeness for the vertebrate set (68% for *E. stoutii,* 66% for *M. limosa*), with similar proportions of fragmented (5.0% and 5.5%, respectively) and missing genes (26.8% and 27.9%, respectively). This shared fraction of missing vertebrate loci likely reflects genes that arose after cyclostomes diverged or are otherwise difficult to identify in hagfish, rather than assembly incompleteness in both species (*32*). The 39 missing vertebrate genes in *M. limosa (*∼1% of the set) that are otherwise present in the *E. stoutii* assembly suggest modest assembly-specific gaps rather than true gene loss.

We next characterized the repeat content of the *M. limosa* and *E. stoutii* genomes. We limited analysis to these assemblies because they were sequenced with long, highly accurate HiFi reads that are more likely to assemble structurally complex regions (*33*). Repeat family classification and comparison is also of particular interest in hagfish because their genomes harbor small chromosomes rich in repeat sequence (*23*). We first identified repeat families *de novo* in the two genomes separately using RepeatModeler (*34*) and TideCluster (*35*). The families were pooled into a single library after removing redundancies (see Methods) and the *M. limosa* and *E. stoutii* genomes were annotated using RepeatMasker(*36*). Repeats occupied 84.0% (3.21 Gbp) of the total *M. limosa* assembly and 79.5% (1.96 Gbp) of the *E. stoutii* assembly (Fig. 1D), values which are well above the ∼4-60% TE content reported for other vertebrate genomes (*37*). Repeats also accounted for 92% of the 1.36 Gbp difference in assembly size between the two species, with 574 Mbp of this sequence called as satellites, 344 Mbp as LTR retroposons, and 184 Mbp as LINEs. The most abundant satellite family in *M. limosa* was present on all 14 major chromosome scaffolds, suggesting a genome-wide expansion of these repeats. Additionally, of the 1.36 Gbp total additional sequence in *M. limosa* relative to *E. stoutii*, 85% lies in sequence within a 10% divergence of its consensus, indicating that there has been a more recent accumulation of repeats in *M. limosa (*fig. S1), consistent with the larger genome size of this species (*38*).

Repeat classes also differed meaningfully between the two species (omnibus chromosome-level permutation test, p < 0.001), with a higher abundance of satellites and LTR retroposons in *M. limosa (*17.9% satellites in *M. limosa* vs. 4.4% in *E. stoutii*, p < 0.001 with 95% CI 9.9-17.0; 11.9% LTR retroposons in *M. limosa* versus 4.6% in *E. stoutii*, p < 0.001 with 95% CI 6.8-7.9; fig. S1). In contrast, DNA transposons were more frequent in *E. stoutii (*17.3%, versus 12.1% in *M. limosa*, p < 0.001, CI 4.4 – 6.0). A large fraction of repeat sequences in both genomes could not be further classified (26.1% in *M. limosa* and 35.6% in *E. stoutii*) by consideration of tandem repeat structure and gene overlap (see Methods). This large unclassified fraction likely reflects a lack of curated repeat annotations unique for hagfish relative to other well-characterized vertebrate lineages.

Finally, we performed whole-genome alignment between *M. limosa* and *E. stoutii* to characterize structural divergence between the genera. This was motivated by both their known karyotypic differences (*Myxine* has 14 chromosomes, while *Eptatretus* has 17) and their evolutionary distance. Anchorwave (*39*)-based alignment revealed that differences in chromosome number between the two species are the result of a small number of fission/fusion events (Fig. 1E). These include three fusion/fission events in which *M. limosa* chromosomes 1, 2, and 5 each correspond to two *E. stoutii* chromosomes and smaller translations involving *M. limosa* chromosomes 11 and 12. Within chromosome alignments, we observed numerous large inversions, including 38 that were > 10 Mbp in size and 35 between 1-10 Mbp in size (shown as anti-diagonal lines in Fig. 1E). This corresponds to ∼3 inversions per 100 Mbp (1-8 total inversions per *E. stoutii* chromosome).

### Genome annotation identifies candidate mucin loci

We next generated genome-wide gene model annotations for *E. stoutii* to aid in identification of candidate mucin loci implicated in the biophysical properties of hagfish slime. *E. stoutii* was annotated using the Eukaryotic Genome Annotation Pipeline (EGAPx) (*40*) from NCBI, a method that incorporates species-specific RNA-sequencing data for transcript-aware annotation paralleling NCBI’s RefSeq annotation approach, while *M. limosa* was annotated by NCBI RefSeq directly (*18*). The *E. stoutii* assembly yielded 41,427 total transcripts corresponding to 22,788 distinct genes, while *M. limosa* had 49,539 transcripts corresponding to 29,709 genes. After collapsing isoforms, there were 18,971 final predicted protein coding genes for *E. stoutii* and 22,116 in *M. limosa*, indicating that the two proteomes are comparable in size despite the *M. limosa* genome being ∼1.5-fold larger.

To classify candidate mucins among the predicted proteins, we searched both species’ proteomes against the Pfam-A domain database using HMMER (*41*). Proteins were classified as mucins if they contained at least one protein match for von Willebrand factor type D domain (VWD), von Willebrand C domain (VWC), cysteine-rich/Cys-knot domain (CysD), or sperm protein, enterokinase, and agrin domain (SEA) (domain E-value < 1 × 10^−10^) (*15*). The tandem repeat domain contained in all canonical mucin loci was not used as criteria because of sequence alignment ambiguity and the higher likelihood of sequence divergence in these regions (*16*). This search identified 54 candidate mucin-like transcripts in *E. stoutii* and 51 in *M. limosa (*tables S4 to S5).

### Tissue-specific mucins of the hagfish slime gland, skin, and barbel

To determine which mucins likely give hagfish slime its biophysical properties, we analyzed RNA-sequencing data from the skin, barbel, and slime gland of multiple individuals from both species (*E. stoutii* and *M. limosa*, table S6). We used skin as the primary comparison tissue for differential expression analysis because the secretory cells of the slime gland, called gland mucous cells (GMCs) and gland thread cells (GTCs), are thought to have evolved directly from large mucous cells (LMCs) and epidermal thread cells (ETCs) in the skin, respectively (Fig. 2A) (*42*). Barbels also share skin’s developmental origin but have been functionally repurposed for sensation (*43*) rather than secretion or defense, making them a useful control tissue to determine if upregulated transcripts in the slime gland and barbels are due to a shared developmental origin. We therefore expected that a mucin specific to slime gland function would be upregulated in slime gland and expressed at low levels or absent in both skin and barbel.

**Fig. 2.**
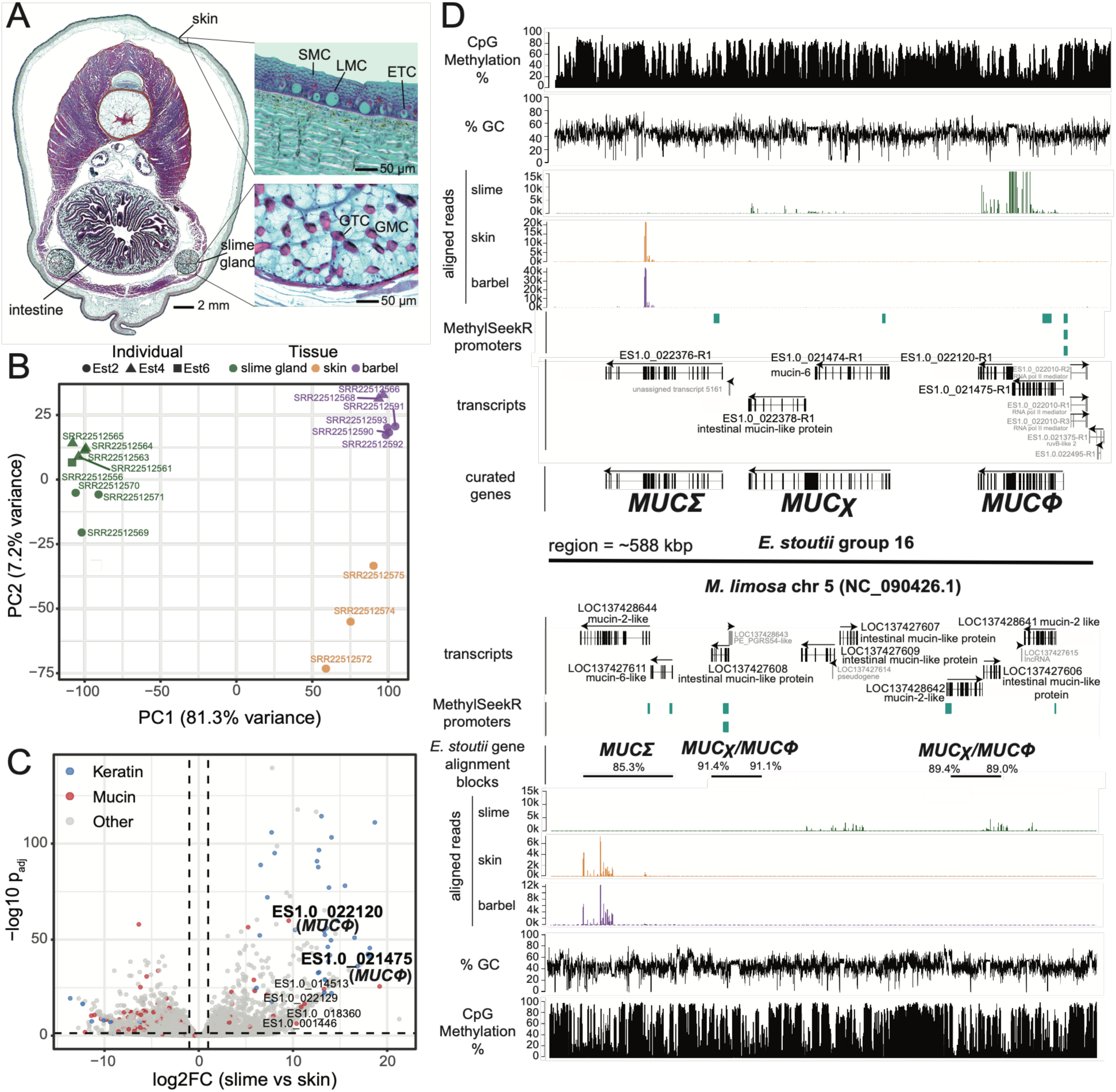
Differential RNA expression across *E. stoutii* tissues reveals the slime-specific mucin MUCΦ. **(A)** Histological cross-section of *E. stoutii* showing the skin, slime gland, and intestine. Insets show the secretory cell types of skin (small mucous cells, SMC; large mucous cells, LMC; epidermal thread cells, ETC) and of the slime gland (gland mucous cells, GMC; gland thread cells, GTC). **(B)** PCA of gene expression (DESeq2-normalized counts) across slime gland, skin, and barbel tissues in *E. stoutii*. **(C)** Volcano plot of differential expression between slime gland and skin in *E. stoutii*. Annotated genes are mucins with log2 fold change ∼ 10 in slime and adjusted p-value < 0.05 (Benjamini-Hochberg), with the highest expressed mucin gene model and another in close genomic proximity (36 bp) in bold. The mucin gene set was identified by HMMER scan of the species proteome against Von Willebrand D domains, CysD domains, and SEA domains. **(D)** Comparison of the slime mucin locus in *E. stoutii* and *M. limosa* based on whole genome alignment. The locus is inverted in *M. limosa* relative to *E. stoutii* and encompasses ∼588 kbp of sequence. For each species, tracks below the gene models show RNA read coverage in slime gland (green), skin (orange), and barbel (purple), along with MethylSeekR predicted promoters, CpG methylation, and GC content. Transcripts with proteins that harbor mucin domains are colored in black, non-mucins in grey. Percent identity in the curated gene alignment blocks for *M. limosa* denote identity to *E. stoutii* genes, excluding the repeat regions. *E. stoutii* group 16 corresponds to chromosome 16.

We performed principal component analysis on the *E. stoutii* slime gland, skin, and barbel RNA-seq data to assess global transcriptomic divergence across the tissues (Fig. 2B). PC1 explained ∼81% of the total variance and separated slime gland from skin and barbel, consistent with the expectation that the slime gland is transcriptomically distinct. We then performed differential expression analysis comparing slime gland to skin and identified multiple transcripts encoding mucins significantly upregulated in the slime gland (Fig. 2C, table S7). The mucin transcript with the largest upregulation, ES1.0_021475, showed 19.19 log2Fold higher expression in the slime gland relative to the skin. A second highly upregulated transcript, ES1.0_022120 (9.55 log2Fold higher expression), is located only 36 base pairs away from ES1.0_021475 in the *E. stoutii* genome assembly, suggesting that the two transcripts are likely a single gene that was incorrectly split in annotation. Manual curation of the gene model across this gap produced a transcript with a complete open reading frame spanning the VNTR, a structure consistent with a secreted mucin (gene size of 79,638 bp, transcript size of 19,444 bp, protein size of 6,368 aa; tables S8 to S9).

The region of chromosome 16 in *E. stoutii* harboring the upregulated mucin in the slime gland contains two additional loci with mucin domains (Fig. 2D). The first is expressed at low levels in the slime gland and is broken into two transcripts in close proximity, ES1.0_021474 and ES1.0_022378. Consistent with the slime-enriched mucin, manual curation to connect these transcripts through the VNTR produces a complete open reading frame (tables S8 to S9). The other mucin in the region, ES1.0_022376, is highly upregulated in skin and barbel. We did not find any additional mucins in the region in *E. stoutii* and therefore named the three mucins in tandem as MUCΦ (slime-enriched), MUCχ (lowly expressed in slime), and MUCΣ (skin/barbel-enriched). All three gene models were further supported by MethylSeekR (*44*), a tool which identifies statistically supported promoter dips from genome-wide methylation calls (Fig. 2D, table S10).

Pairwise alignment of MUCΦ and MUCχ indicated that the two genes are highly similar to one another. Excluding the VNTRs, these genes showed 78.4% sequence identity including gaps and 85.6% identity excluding gaps. These similarities and their tandem arrangement on chromosome 16 in *E. stoutii* suggest that MUCΦ and MUCχ arose via gene duplication. We calculated dN/dS (*45*) across the aligned protein-coding sequences and found a ratio of 0.6088 (VNTR excluded), a signal consistent with purifying selection acting on both genes.

We next searched for the syntenic counterparts to the *E. stoutii* chromosome 16 mucin loci in *M. limosa, E. burgeri,* and *E. atami* through protein alignment to the genomes. In the *Eptatretus* species, we found numerous assembly gaps throughout the region (∼150 in *E. burgeri,* ∼50 in *E. atami)* and therefore restricted the comparison to *M. limosa (*only 4 small gaps across the region). MUCΣ aligned to a region on chromosome 5 in *M. limosa* containing LOC137427611 and LOC137428644 (85.3% sequence identity, excluding the VNTR); however, MUCΦ and MUCχ aligned nearly equally well to LOC137427606/LOC137428642 and LOC137427608 in *M. limosa*. Based on differential expression of these loci in *M. limosa* and on the region being a single syntenic block across species, we assigned LOC137427606/LOC137428642 as the most likely counterpart to MUCΦ (slime-enriched mucin; Fig. 2D, fig. S2, table S11). We were unable to apply the same manual curation approach used for the *E. stoutii* genes to resolve loci in *M. limosa* that were broken into multiple transcripts because no combination of predicted exon boundaries produced a complete open reading frame. This could reflect assembly errors that disrupted the true reading frame or genuine fragmentation of the genes, although the latter is less likely because no single transcript included the full complement of domains expected for a secreted mucin. In addition, we identified several other mucin transcripts in the region, including one near the MUCΦ counterpart (LOC137428641) and two located between the MUCΦ and MUCχ counterparts (LOC137427607 and LOC137427609). LOC137427607 and LOC137427609 are oriented in opposite directions and thus may reflect an assembly artifact rather than true gene structure. Together, these findings indicate that the slime-enriched mucin gene MUCΦ and its arrangement with other mucins in tandem is conserved across both *E. stoutii* and *M. limosa*, despite the divergence time between the two hagfish genera (Fig. 1A).

To determine whether this conservation extends to the regulatory architecture of each locus, we scanned the predicted promoters of MUCΣ, MUCχ, and MUCΦ for transcription factor (TF) binding motifs using FIMO (*46*). We restricted this analysis to the loci in *E. stoutii* because the orthologs in *M. limosa* were incompletely annotated. The promoters for *E. stoutii* MUCΣ, MUCχ, and MUCΦ contained many overlapping motifs (FIMO, q < 0.05), including 150 hits (12 TFs) for MUCΣ, 108 hits (11 TFs) for MUCχ, and 189 hits (19 TFs) for MUCΦ (table S12). Six TFs (ZNF281, RREB1, KLF9, ZNF582, ZSCAN4, and ZNF384) were detected in all three promoters, indicating that the genes likely share some regulatory architecture from a common ancestral gene. MUCΦ carried the largest set of promoter-unique motifs (11, versus 6 in MUCΣ and 3 in MUCχ), including a JUN site (q = 0.0454) and a composite POU2F1::SOX2 site (q = 0.00267) separated by 32 bp (start-to-start distance). This observed co-occurrence and proximity was unlikely to have arisen by chance (permutation test, empirical p < 1 × 10^−4^) and is notable given that SOX2 has an established role in goblet cell differentiation (*47*) and JUN/AP-1 is a canonical stress-response transcription factor(*48*). To confirm this finding was not an artifact of testing a single pair of binding sites, we extended the permutation framework to all pairwise combinations of the 19 motifs that were significant in the MUCΦ promoter and found that the JUN/POU2F1::SOX2 pair remained significant after multiple testing correction (q ∼ 0). We also tested whether a composite element with this significance occurred elsewhere in the genome by chance and found only one other promoter met the same thresholds. This promoter corresponded to ES1.0_006593, a cornichon homolog 2-like gene with no known mucin role (empirical p = 9.7 × 10^−6^).

### Discovery of a gut-specific mucin

Given the low expression of MUCχ in the slime gland and absence from skin and barbel, we hypothesized that this mucin is gut specific. We generated 3’ end-counting RNA-seq data from slime gland, skin, foregut, midgut, and hindgut from one individual for each species and compared normalized read counts across tissues to descriptively assess whether MUCχ or other mucins are gut-enriched in their expression profiles (tables S13 to S14).

First, we examined whether MUCΦ, MUCχ, or MUCΣ were expressed in the three gut tissues (Fig. 3A). Consistent with earlier findings, MUCΦ was enriched in the slime gland and MUCΣ was enriched in the skin for both species. MUCχ also had elevated expression in the slime gland, but because MUCΦ and MUCχ share sequence similarity outside of their VNTR exons, some of this signal could reflect mismapping between the two paralogs. None of the three tandem mucins showed expression elevation in any of the three gut tissues examined.

**Fig. 3.**
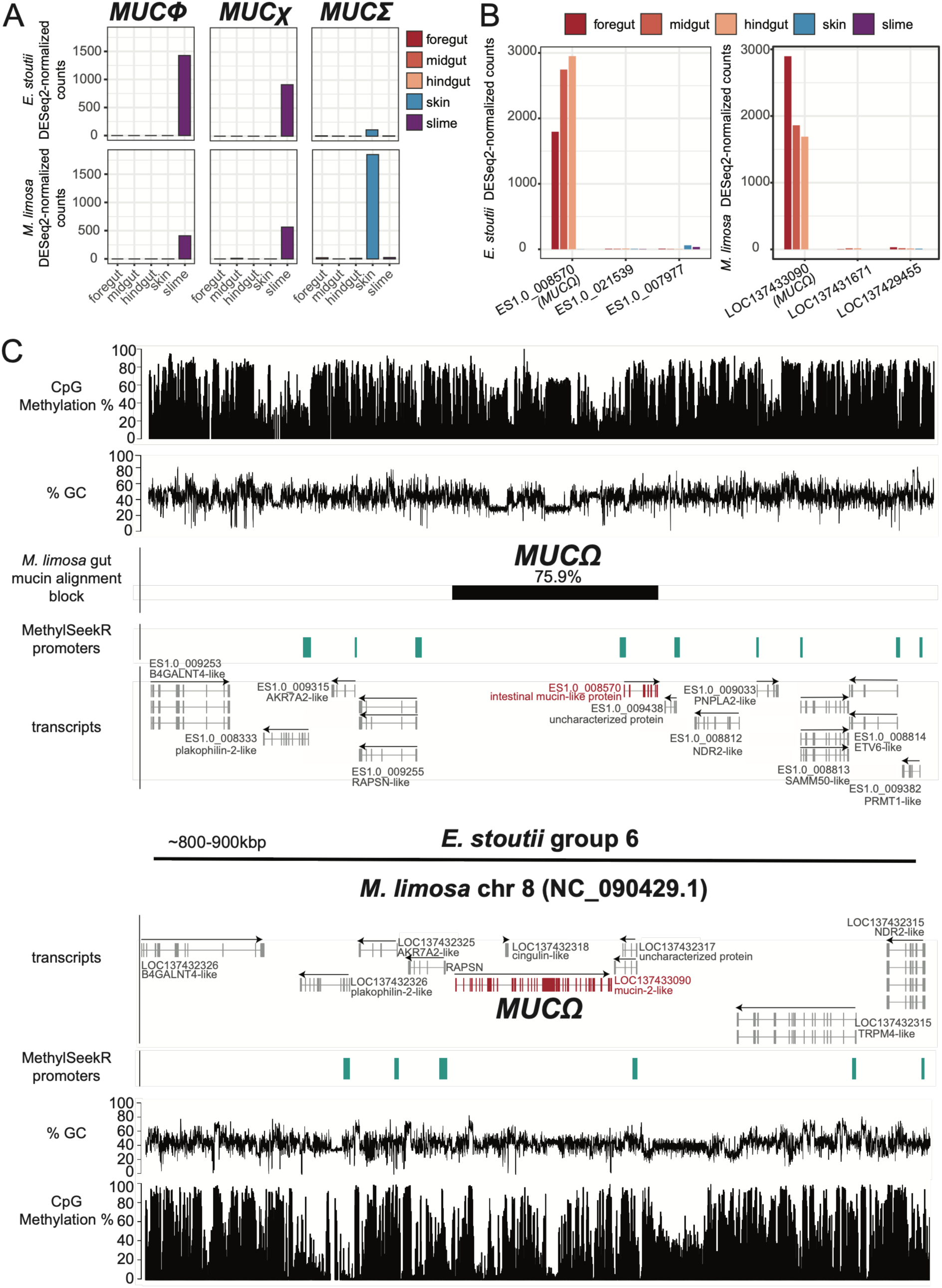
Tissue-specific expression and genomic context of the gut-enriched mucin in *E. stoutii* and *M. limosa.* **(A)** DESeq2 size-factor normalized expression of slime gland and skin/barbel-enriched mucins across three gut tissues (foregut, midgut, and hindgut), slime gland, and skin in *E. stoutii (*top row) and *M. limosa (*bottom row). Bars indicate mean normalized counts per tissue. **(B)** Top gut-enriched mucin candidates in *E. stoutii (*left) and *M. limosa (*right), identified from Pfam VWD/CysD/SEA domain annotations and ranked by gut fold-change relative to skin and slime gland. **(C)** Genomic architecture surrounding the top gut-enriched mucin candidate from panel B (gene model shown in red). The locus is inverted in *M. limosa* relative to *E. stoutii* and accounts for ∼800-900 kbp per species. For each species, tracks below the gene models show MethylSeekR predicted promoters in green, with CpG methylation, and GC content shown above for *E. stoutii* and below for *M. limosa*. Percent identity in the curated gene alignment block for *E. stoutii* denotes identity to the complete gene model in *M. limosa*, excluding the repeat region. *E. stoutii* group 6 corresponds to chromosome 6.

To identify if a different mucin is enriched in the hagfish gut, we compared mean expression of all transcripts annotated as mucins across the three gut tissues against mean expression in the slime gland and skin (Fig. 3B). This yielded a single gene per species that was highly upregulated across all gut tissues and minimally expressed in the slime gland/skin. The corresponding transcripts, ES1.0_008570 in *E. stoutii* and LOC137433090 in *M. limosa*, map to a syntenic region on chromosome 6 in the *E. stoutii* assembly and chromosome 8 in the *M. limosa* assembly (Fig. 3C). Unlike the slime mucin locus, only a single mucin transcript was found in this region for both species, and we therefore named this mucin MUCΩ (table S9). The *M. limosa* gene model for MUCΩ spans the VNTR region and includes domains mapping to the N– and C-terminal portions of typical secreted mucins, but the homologous transcript in *E. stoutii* only contains C-terminal domains (and no VNTR). Liftover of the non-VNTR portion of *M. limosa* MUCΩ yielded a region in *E. stoutii* overlapping ES1.0_008570 with 75.9% sequence identity, indicating that this locus is likely the gut mucin but is erroneously annotated. We were unsuccessful in performing exon liftover due to sequence divergence and thus could not manually curate the complete gene model for MUCΩ in *E. stoutii*.

Using the same promoter analysis applied to MUCΦ, MUCχ, and MUCΣ, we next asked whether MUCΩ’s promoter in *M. limosa* carries a distinctive regulatory architecture. We restricted these analyses to MUCΩ in *M. limosa* because the orthologous gene in *E. stoutii* was incompletely annotated. FIMO identified 22 significant motifs (q < 0.05) for MUCΩ, none of which included POU2F1::SOX2 (table S15). Instead, this promoter featured a dense cluster of AP-1/JUN-family motifs (FOS, JUN::JUNB, FOSL2::JUND, ATF3, ATF7, JDP2) together with ZFP42 and a second independent JUN site 254 bp away. All pairwise combinations of these motifs were significant upon permutation testing and correction. Unlike MUCΦ, these results indicate that MUCΩ’s regulation is likely determined by a broader set of transcription factors.

### Phylogeny and structural classification of four key hagfish mucins

To resolve the evolutionary origins of MUCΦ, MUCχ, MUCΣ, and MUCΩ and improve gene annotation, we reconstructed a phylogeny of the secreted mucin families MUC2, MUC5, MUC6, and MUC19 across vertebrates. We selected taxa that occurred on either side of ancestral gene duplication events thought to give rise to each mucin gene family (table S16). These included the jawless fishes (hagfishes and lampreys), cartilaginous fishes, ray-finned fishes, coelacanths, lungfishes, amphibians, reptiles, and mammals (*49*). The phylogeny recapitulated the expected monophyletic origin of each major secreted mucin gene family across species (Fig. 4A, fig. S3) (*15*). Within the tree, MUCΦ and MUCχ clustered tightly within the jawless fish lineage of *MUC19* in a manner consistent with a more recent duplication within the hagfish lineage. MUCΣ also fell within this jawless fish lineage in *MUC19* but was considerably more diverged from MUCΦ and MUCχ, indicative of an earlier duplication that predates the split between ancestral lamprey and hagfish lineages. We have accordingly renamed the three genes to MUC19Φ, MUC19χ, MUC19Σ.

**Fig. 4.**
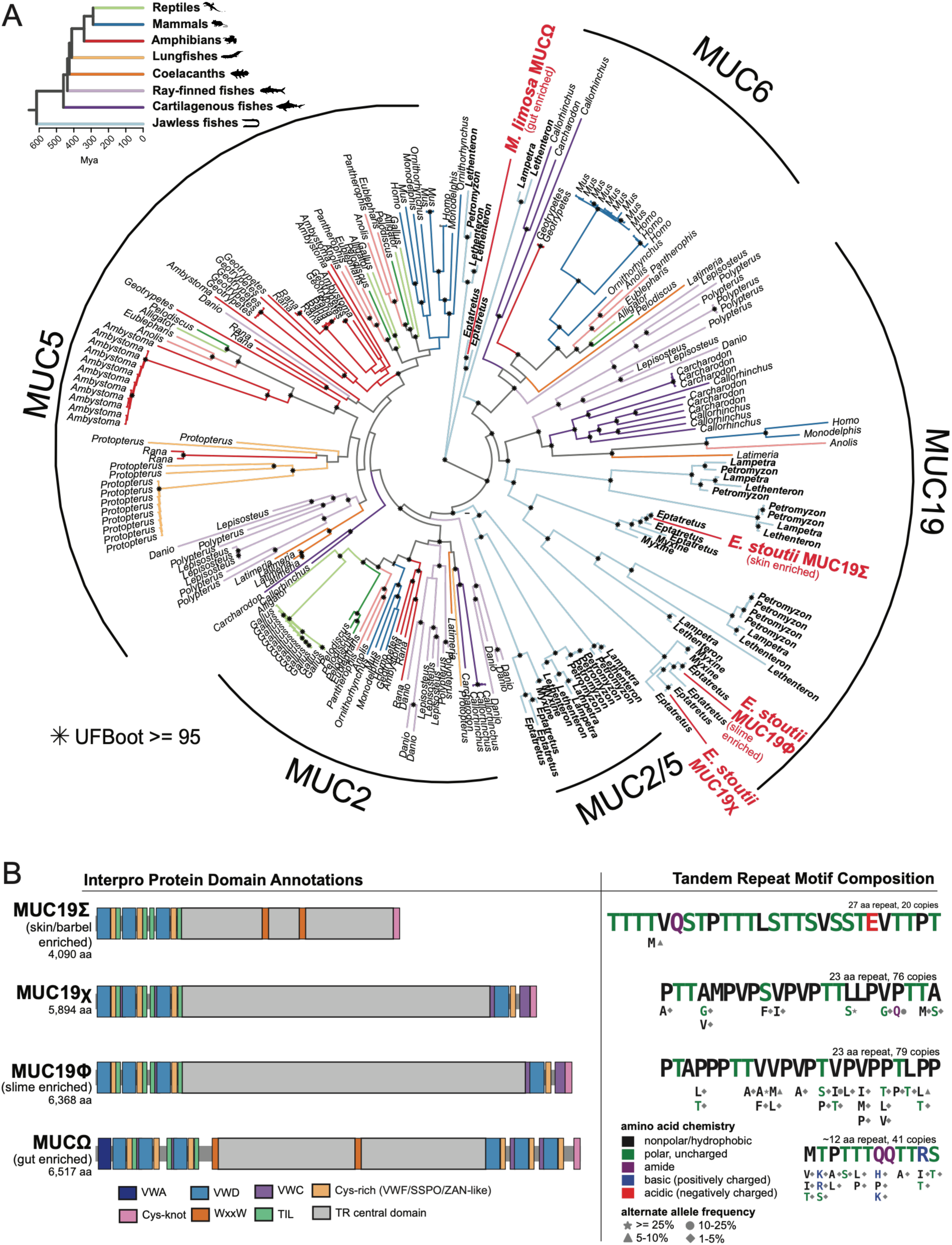
Phylogenetics of the vertebrate secreted mucin gene family and classification of slime gland-, skin/barbel-, and gut-enriched mucins. (A) Phylogeny of vertebrate secreted mucins spanning the MUC2, MUC5, MUC6, and MUC19 families. Tree rooted on cyclostomes and tip labels depict the genus identity of the corresponding sequence. Family assignment was orthology-based and branch colors denote major vertebrate lineage assignment per inset reference cladogram. **(B)** InterPro domain architecture (left) and tandem repeat motif composition (right) of the four secreted hagfish mucins from panel A. Sequence logos of each protein’s tandem repeat composition were built from all repeat copies matching the dominant motif within ∼35% mismatch. Residue color denotes side-chain chemistry designations. Repeat copy numbers reflect only copies matching the dominant motif within ∼35% mismatch.

In contrast, MUCΩ could not be assigned to an established mucin gene family with confidence. It instead falls within a cyclostome-specific clade (hagfish and lamprey) that branches near the base of the rooted tree and outside of the MUC2, MUC5, MUC6, and MUC19 clades (Fig. 4A). In the larger superfamily tree, the clade containing MUCΩ groups weakly with MUC6 and MUC19 (UFBoot = 82, fig. S3). This placement suggests that MUCΩ is not clearly orthologous to previously annotated vertebrate mucins, reflecting either an ancient cyclostome mucin lineage or a rapidly evolving lineage where its relationship can no longer be clearly defined. We therefore retain its nomenclature as simply MUCΩ.

We next compared the protein domain architecture across the four mucins. MUC19Φ and MUC19χ from *E. stoutii* feature identical organization and copy number for seven secreted mucin domains (VWD, WxxW, VWC, TIL, Cys-rich, TR, and Cys-knot; Fig. 4B). The genes also share a 23 amino acid VNTR repeat unit, though their canonical repeat motifs differ. MUC19Φ is considerably longer than MUC19χ, with the sequence length differences occurring primarily within the central tandem repeat domain. Unlike MUC19Φ and MUC19χ, MUC19Σ and MUCΩ each contain two CysD domains that interrupt the tandem repeat region into discrete subdomains. MUCΩ additionally features a VWA domain at its N-terminus not found in the other three mucins. Unlike VWD domains that impart disulfide-mediated multimerization, VWA domains typically mediate non-covalent, metal-ion-dependent protein-protein adhesions (*50*, *51*). This distinction in domain compositions suggest that, in addition to phylogenetic isolation, MUCΩ may be also functionally distinct from the other three mucins.

To determine if MUC19Φ, MUC19χ, or MUC19Σ are consistent with the biochemically characterized hagfish slime mucin in Salo et al. (*12*), we compared the predicted amino acid composition of each protein to the values reported for two purified mucous vesicle fractions in that study (fig. S4). These experimental values were generated twice in Salo et al. (*12*), once by sulfitolysis to reductively cleave disulfide bonds and again by oxidative cleavage of disulfide bonds (both methods to solubilize the mucin for accurate amino acid quantification). MUC19Φ and MUC19χ closely matched the reported composition across nearly all amino acids, including for the two most abundant residues of proline (29.5% and 25.9% for MUC19Φ and MUC19χ, respectively, versus 27.0% and 26.5% in the two Salo fractions) and valine (13.8% and 13.7%, versus 13.9% and 13.7%). In contrast, MUC19Σ diverged substantially from the reported composition, especially for threonine residues (34.2% versus 18.9–19.1% in the Salo fractions) and serine (12.2% versus 2.5–4.2% among the three curated mucins and Salo fractions). These results indicate that MUC19Φ and MUC19χ, rather than MUC19Σ, are the most likely mucins originally isolated and characterized by Salo et al. from hagfish slime gland secretions.

### Glycoproteomic confirmation of slime mucin identity

In addition to genomic and transcriptomic evidence implicating MUC19Φ as the primary mucin in hagfish slime, we sought corroborating evidence at the protein level. We performed glycoproteomic analysis of the mucus component in hagfish slime to identify the most abundant proteins in this secretion and to map glycan structure diversity. Because glycosylation strongly shapes mucin biochemical and biophysical behavior (*52*), the glycan diversity in hagfish slime may be especially relevant to clogging performance and deployment mechanics in sea water (*53*).

Glycoproteomic analysis of the mucosal fraction of *E. stoutii* slime identified MUC19Φ as one of the two most abundant proteins, with a total ion intensity (1.42 × 10^9^) comparable to the top-ranked protein (1.41 × 10^9^), and the only mucin detected among all recovered peptides (Fig. 5A, fig. S5, tables S17 to S18). Given that MUC19Φ and MUC19χ have similar N and C-terminal sequences, we next determined whether the recovered peptides more confidently map to one paralog versus the other. Of the 163 peptides matching either protein, 94 were specific to MUC19Φ, 34 were shared, and none were specific to MUC19χ. These results further confirm that MUC19Φ is the secreted mucin present in hagfish slime.

**Fig. 5.**
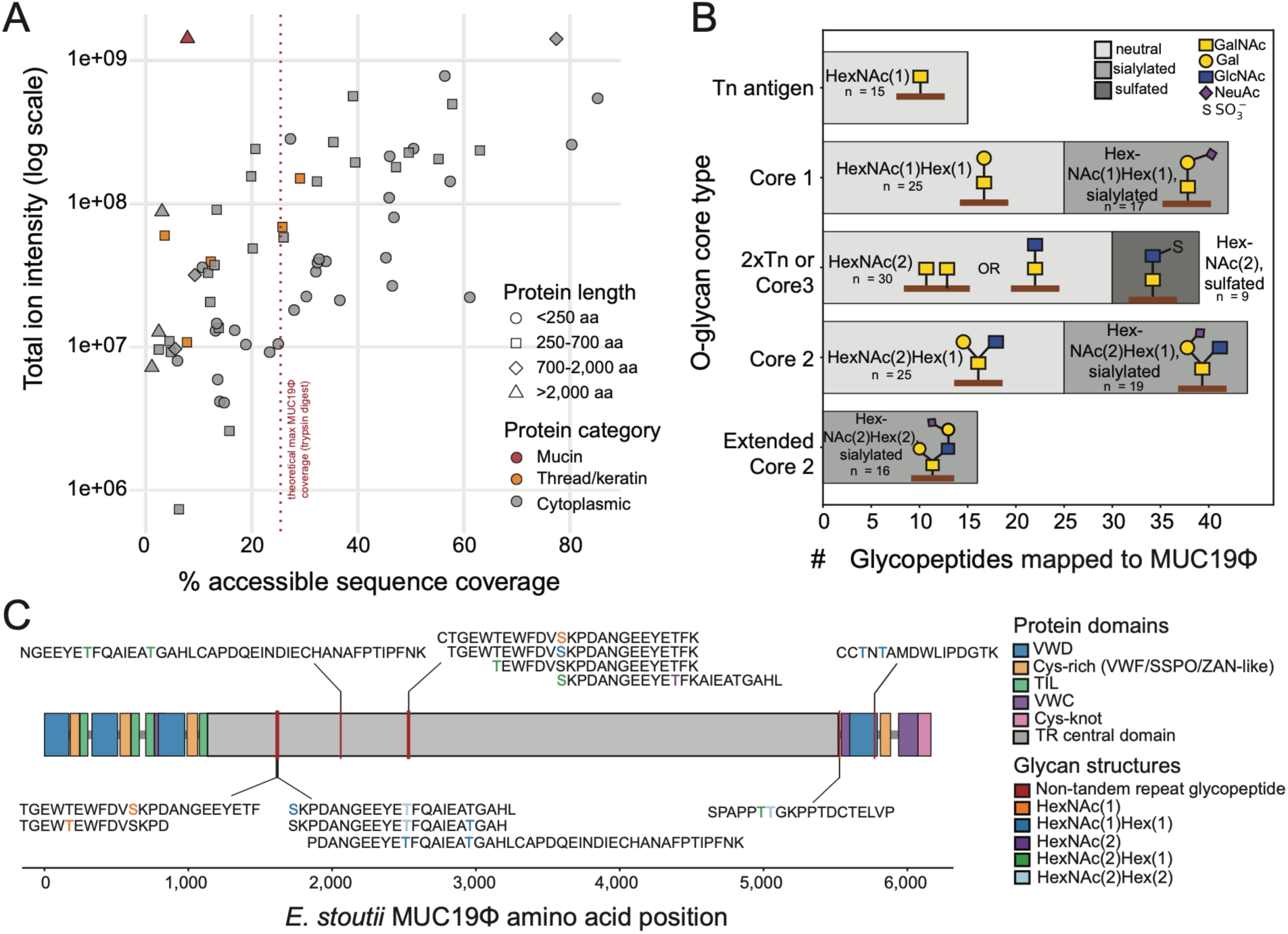
Glycoproteomic characterization of *E. stoutii* slime. **(A)** Relative abundance and sequence coverage of proteins in the mucosal fraction of *E. stoutii* defensive slime (dual ImpA/trypsin digestion). **(B)** O-glycan core structures identified across all glycopeptides matching to MUC19Φ. **(C)** Linear protein domain map of MUC19Φ based on InterProScan annotation with mapped non-Tandem Repeat glycopeptides. Residues harboring glycans color-coded based on glycan class.

We next categorized the glycan repertoire of glycopeptides mapping to MUC19Φ (Fig. 5B). We found substantial diversity in glycan structure, consistent with what has been described in human mucins (*54*) (fig. S6, table S19). We also unexpectedly found evidence of a sulfated (rather than sialylated) set of glycopeptides (figs. S7 to S8, table S20). Sulfate groups are typically difficult to detect by mass spectrometry because they are highly labile and tend to be lost during ionization (*55*). Manual curation of spectra indicated that sulfation was the most parsimonious explanation for nine peptides. We also found evidence of protein sulfation in which a sulfate group was added directly to an amino acid rather than the terminal position within a glycan chain (fig. S9).

Given that peptides from the tandem repeat region of MUC19Φ are difficult to map due to the repetitive nature of the underlying sequence, we instead mapped peptides from the other domains to resolve site-specific distributions of glycans (Fig. 5C). This analysis identified two stretches of MUC19Φ that yielded multiple overlapping peptides with distinct glycan structures at the same amino acid position. For example, the serine within the motif “TEWFDVSKPDANGE” carried three different glycans across separate peptides–HexNAc(1), NexNAc(1)Hex(1), and HexNAc(2)Hex (1). This site-specific glycan heterogeneity, termed “microheterogenity”, suggests that hagfish slime mucin derives much of its biomolecular diversity from glycosylation beyond what is encoded by protein sequence alone, a feature similar to human mucins (*56*).

## DISCUSSION

We integrated genomics, transcriptomics, and proteomics to identify MUC19Φ as the predominant mucin in hagfish defensive slime. MUC19Φ was the most highly upregulated mucin in the slime gland relative to skin in both *E. stoutii* and *M. limosa*, indicating that this mucin is a consistent feature across genera. MUC19Φ was also one of the two most abundant proteins in the mucus fraction, with peptides identified from glycoproteomic analysis spanning glycosylated and non-glycosylated domains.

While the amino acid compositions of MUC19Φ and MUC19χ are too similar to determine with certainty which matches the bulk composition reported by Salo et al. (*12*), the peptides recovered in our proteomic data were sufficient to confirm MUC19Φ as the primary slime mucin. Given that the thread component of hagfish slime contains multiple keratin-like proteins (*53*) and that previous studies have identified two kinds of functionally distinct mucous vesicles (*57*, *58*), we anticipated that the mucus component would similarly contain more than one mucin; however, our data suggest that a single mucin predominates. We also expected that, given the phenotypic novelty of hagfish slime, the main mucin expressed in the slime gland would be highly divergent from mammalian mucins, but MUC19Φ harbors common gel-forming mucin domains, such as VWD, VWC, cysteine-rich, and a PTS-rich VNTR (*15*). Since MUC19Φ itself is not especially distinctive, other features of this locus may contribute to the unusual properties in hagfish slime, such as differential glycosylation or transcriptional regulation.

Based on sequence alone, MUC19Φ may be less glycosylated than other secreted mucins. Although serine and threonine (S/T) content indicates only potential O-glycosylation sites and not glycan occupancy, MUC19Φ’s S/T content is roughly 19%, whereas MUC19Σ contains ∼46%, MUC19χ ∼23%, and MUCΩ ∼37%. By comparison, the lowest average S/T content among secreted, gel-forming mucins in humans is ∼33% (MUC5B) (*17*). Salo et al. (*12*) estimated that the carbohydrate content of the slime is ∼12% by weight, compared to the 50-80% carbohydrate by weight observed in human gel-forming mucins (*52*). Beyond the extent of glycosylation, the composition of these glycans also appears unusual. Salo et al. (*12*) found that slime mucus is highly sulfated but low in sialic acid relative to its carbohydrate content, consistent with earlier histochemical evidence of sulfomucins in *E. stoutii*. They attributed minimal periodic acid-Schiff (PAS) staining of the mucus to sulfation rather than the absence of glycans (*12*). Our glycoproteomic data indicated that MUC19Φ can harbor sulfate groups at both the glycan and peptide levels, although the labile nature of sulfation makes these modifications difficult to detect and quantify comprehensively with this approach. Together, these observations suggest that MUC19Φ may carry sparse and sulfated glycans compared to other mucins, a combination which may impact the charge and hydration of deployed slime in seawater. Rheology of native gland exudate before and after treatment with sialidases, sulfatases, and/or O-glycosylases could test whether any or all of these features contribute to the viscoelasticity of this biomaterial and provide new insights into the molecular basis of the proposed net cationic charge of hagfish slime (*59*).

A second feature that may distinguish MUC19Φ is its unique regulatory sequence. Motif analysis of the promoter regions of MUC19Φ (*E. stoutii*), MUC19χ (*E. stoutii*), MUC19Σ (*E. stoutii*), and MUCΩ (*M. limosa*) revealed a significant POU2F1::SOX2 composite motif located near a JUN/AP-1 motif upstream of MUC19Φ. We found AP-1 sites in the MUC19Φ and MUCΩ promoters, consistent with the role of AP-1 in regulating mucin expression in response to secretory and/or stress signaling; however, the POU2F1::SOX2 motif was only found upstream of MUC19Φ. SOX2 is required for the differentiation of secretory cell types, including airway goblet cells (*47*), and this motif may contribute to the high expression of MUC19Φ in the slime gland mucous cells. Because motif predictions alone cannot establish regulatory function, future work should include profiling chromatin accessibility and transcription factor binding dynamics in the slime gland.

The tandem arrangement of MUC19Σ, MUC19χ, and MUC19Φ may preserve a record of not only how the slime gene evolved, but also how the cell types in the slime gland arose. Zeng et al. (*42*) proposed that hagfish slime glands arose from the epidermis, with gland thread cells (GTCs) deriving from epidermal thread cells (ETCs), gland mucous cells (GMCs) deriving from large epidermal mucous cells (LMCs), and the small mucous cells (SMCs) in the skin having no gland counterpart. Our phylogenetic analysis of the vertebrate secreted mucin gene family is compatible with this model, wherein an ancestral MUC19Σ-like gene expressed in the skin gave rise to the ancestor of MUC19χ and MUC19Φ via gene duplication. Following invagination of the skin to form the slime glands, this ancestral gene duplication gave rise to MUC19χ and MUC19Φ, with MUC19Φ diverging further to become the dominant slime gland mucin and MUC19Σ retaining skin specificity. SMCs vastly outnumber LMCs in the hagfish epidermis (∼430,000 vs. ∼92 per mm^2^, respectively (*42*)) and are therefore the likely source of the MUC19Σ differential expression enrichment in our transcriptomics data. In contrast, MUC19χ is expressed at very low levels in the slime gland but may be enriched in LMCs, while its sister MUC19Φ experienced regulatory divergence in its phenotype specification to the slime gland.

This scenario parallels the proposed model outlined in Zeng et al. for hagfish thread cell evolution in which GTCs in the slime gland were derived from ETCs of the skin. Notably, MUC19Σ, MUC19χ, and MUC19Φ all cluster to the MUC19 gene family, which in humans is a mucin almost exclusively expressed in glandular tissues like the salivary glands and tracheal submucosal glands (*60*). This raises the possibility that the MUC19 gene family was ancestrally expressed in secretory epithelia broadly but restricted to glandular tissues independently in hagfish and humans. Experimental validation of MUC19χ’s expression in LMCs, such as through in situ hybridization/immunohistochemistry of the skin and single-cell RNA-sequencing, would further evaluate our proposed model of cell type evolution in the slime gland.

Future efforts in comparative hagfish genomics would be strengthened by the construction of more complete genome assemblies for the *Eptatretus* and *Myxine* lineages. We found that the *E. stoutii* genome was notably more difficult to accurately sequence and assemble than other vertebrates (*25*), a feature which was probably due in part to co-precipitated contaminants during sequencing and the high repeat content of the genome itself. These limitations likely led to the fragmentation of the MUC19Σ, MUC19χ, and MUC19Φ gene models in *E. stoutii* and the MUCΩ gene model in *M. limosa*. Furthermore, we identified numerous additional mucin loci in the *E. stoutii* genome annotation that are probably fragmented and would similarly benefit from a more contiguous assembly. Continued advancements in long-read sequencing and assembly algorithms should allow for more complete assessment of these loci and increase the feasibility of sequencing additional species across the *Myxine* and *Eptatretus* lineages. Additionally, sequencing multiple individuals per species would reveal how much meaningful variation exists at hagfish mucin VNTRs within species and whether selection constrains variation at these loci. More broadly, our work illustrates how multi-omic approaches can unravel the molecular basis of unusual traits in non-model organisms.

## METHODS

### Animal, tissue, and slime collection

Pacific Hagfish (*Eptatretus stoutii*) were collected using baited traps at a depth of 400 meters near the Palos Verdes peninsula in southern California. Western Atlantic Hagfish (*Myxine limosa*) were collected using baited traps 18 km east of Appledore Island in the Gulf of Maine at a depth of 150 meters.

Hagfish tissues were collected from hagfishes euthanized via MS-222 overdose (1 hour in 400 mg/L) followed by decapitation. Skin, slime gland, barbel, liver, eye, and intestine tissues for RNAseq analysis were dissected from freshly euthanized hagfishes and stored in RNAlater until processing. DNA for genomic analysis was collected from ovary tissue from a sexually mature female Pacific Hagfish that was euthanized as described above. Tissues from *E. stoutii* were fixed for histology in 10% neutral-buffered formalin and shipped in 70% ethanol to Wax-it Histology Services Inc., (Vancouver, BC, Canada) for paraffin embedding, sectioning, Hematoxylin and Eosin (H&E) staining, and mounting using standard protocols.

Defensive slime for glycomic and glycoproteomic analysis was collected from a Pacific Hagfish anesthetized using clove oil (150 mg/L). Slime exudate was expressed from several slime glands using mild electrical stimulation (*11*) and stirred into 250 mL of 10 mM dithiothreitol (DTT), which is known to liquify hagfish slime mucus via reduction of disulfide crosslinks (*61*). Slime threads were collected onto a glass rod by twirling, leaving a thick solution of isolated slime gland mucus. Isolated mucus was flash frozen in liquid nitrogen and shipped on dry ice to the Complex Carbohydrate Research Center in Georgia, USA for glycoproteomic analysis.

### DNA/RNA extraction and sequencing

High-molecular-weight DNA for initial PacBio HiFi sequencing was extracted from *E. stoutii* frozen ovary using the Monarch HMW Tissue Extraction Kit (#T3060L), followed by standard PacBio HiFi library preparation and sequencing on two SMRT cells. To determine if mucopolysaccharide contamination decreased the initial sequencing yield, DNA was re-extracted from a separate piece of frozen tissue (same individual) using a hybrid protocol combining the Monarch kit with a glycoprotein crash-out method by Sokolov et al(*26*).

Specifically, the tissue was lysed following the Monarch protocol and taken through a precipitation in which salt and SDS were used to form an insoluble network to trap glycoprotein contaminants. Following centrifugation, the soluble lysate containing the DNA fraction was carried forward through the remainder of the Monarch protocol. HiFi library prep and sequencing were performed as above for an additional SMRT cell.

High-molecular-weight DNA for UL-ONT sequencing was extracted from *E. stoutii* frozen ovary using a phenol-chloroform protocol adapted from Logsdon et al. (*62*) Cells were lysed in a low-detergent lysis buffer (0.5% SDS) supplemented with RNAse A, followed by proteinase K digestion. The lysate underwent two rounds of phenol-chloroform isoamyl alcohol extraction using high-density gel-phase separation tubes. DNA was recovered from the aqueous phase by ammonium acetate/ethanol precipitation, spooled directly from solution, washed with 70% ethanol, and resuspended over several days at 4°C without agitation to avoid shearing.

Sequencing libraries were prepared using the Oxford Nanopore Ultra-Long DNA Sequencing Kit (SQK-ULK001) with a glass-bead-based cleanup to better retain ultra-long fragments. Libraries were sequenced across eight PromethION flow cells using R10.4.1 chemistry. Base calling was performed using dorado (v0.8.2) with the super-accuracy (sup) model.

Hi-C libraries were prepared from frozen *E. stoutii* ovary pieces using the Arima High Coverage Hi-C kit, according to the manufacturer’s protocols (Arima library prep module, PN A303011). A cell line library for GM12878 was run in parallel as a positive control (*63*) and shallow-sequenced for QC, showing low PCR duplication (0.2%) and a high proportion of long-range cis contacts (51.5% at > 15kbp). Two Hi-C libraries were sequenced for *E. stoutii* to increase sequencing depth and improve contact map resolution for chromosome-scale scaffolding in genome assembly.

RNA-sequencing for genome annotation and differential expression analyses was performed in 7 tissues (slime gland, skin, barbel, eye, gill, heart, and liver) for *M. limosa* and *E. stoutii*. Total RNA was extracted using the TRIzol Plus RNA purification kit (Invitrogen, #12183555), libraries were quality checked using a Bioanalyzer, and poly-A enriched RNA (paired-end, 150 bp) was sequenced by Novogene USA. For the gut RNA-sequencing experiment, total RNA was extracted from foregut, midgut, hindgut, slime gland, and skin tissue from *M. limosa* and *E. stoutii*. Frozen tissue was thawed at room temperature in TRIzol (Invitrogen, #15596026) and homogenized using a Qiagen TissueRuptor (#9001271). Once fully dissociated, RNA was purified using the Direct-zol RNA Miniprep column-based kit (Zymo Research, #R2052) with DNAse digestion. Gene expression was quantified using 3’ poly (A)-primed RNA-sequencing (Plasmidsaurus), targeting a depth of approximately 10 million reads per sample.

### Read filtering and *E. stoutii* genome assembly

Prior to assembly, ONT reads were filtered using fastplong (v0.2.2) (*64*) with the following parameters: –V –5 –3 –W 250 –M 7 –q 7 –u 50 –l 5000. The initial phased, unscaffolded assembly was generated using hifiasm v0.24.0 (*28*) and incorporated HiFi reads for initial assembly, UL-ONT for contiguity, and Hi-C for phasing. Given that both somatic and germline genomic context were expected from the input tissue (ovary), hifiasm was run assuming four distinct haplotypes (--n-hap 4) using the following parameters: –-primary –D 25.0 –N 700 –l 3 –-dual-scaf –-telo-m CCCTAA (CCCTAA used as the vertebrate telomere repeat motif). The initial assembly was then scaffolded into chromosome-scale groups using the Hi-C data with HapHiC v1.0.6 (*29*) set to 17 as the expected number of chromosomal groups (*1*). The resulting Hi-C contact heatmap for this final scaffolded assembly was visualized using Juicebox (*65*) to confirm proper ordering and orientation of the major scaffolds.

Assembly accuracy and completeness was assessed with k-mer based methods. K-mers (k = 27) were counted in the PacBio HiFi reads (140.8 Gbp in total) with Meryl v1.4.1 and Merqury v1.4.1 (*30*) was used to estimate a per-base consensus quality value (QV, from assembly k-mers absent from the reads) and a completeness estimate (the fraction of reliable read k-mers present in the assembly). The primary assembly was evaluated both alone and together with alternate contigs.

### Comparison of hagfish assemblies

We downloaded publicly available genome assemblies and their corresponding summary statistics for three other hagfish species from NCBI. These included assemblies for *Eptatretus atami (*GCA_035128595.1), *Eptatretus burgeri (*GCA_056783735.1), and *Myxine limosa (*formerly *Myxine glutinosa,* GCF_040869285.1). Divergence time estimates for the four species were obtained from Brownstein & Near (*66*). Additionally, we assessed recovery of conserved orthologs in the *E. stoutii* and *M. limosa* assemblies using compleasm v0.2.9 (*31*) against the eukaryota, metazoa, and vertebrata gene sets. Genes annotated as complete included both single-copy and duplicated gene annotations.

Whole-genome alignment between the *M. limosa* and *E. stoutii* assemblies was performed using AnchorWave (*39*) (Anchored Wavefront Alignment). We used the alignment mode designed to accommodate relocations, inversions, chromosome fusions, and whole-genome duplication because *Myxine* and *Eptatretus* feature extensive karyotype differences (*67*). We selected Anchorwave over minimap2 (*68*) for whole-genome alignment because minimap2 relies on local sequence similarity via minimizers and seed chaining, an approach well suited to closely related genomes but prone to failure for species with high divergence. AnchorWave uses collinear anchors derived from conserved gene order to guide alignment, allowing it to more reliably identify blocks of synteny without relying on sequence similarity alone; however, this approach loses the fine-grained, base-level resolution provided by minimap2 and therefore cannot predict precise synteny.

### Genome annotation for genes, methylation, promoters, and protein domains

For *E. stoutii*, assembly-wide gene model annotation was performed using the NCBI Eukaryotic Genome Annotation Pipeline (EGAPx)(*40*) and incorporated all available paired-end RNA-seq data generated per species, including slime gland, skin, barbel, eye, gill, heart, and liver. We downloaded the NCBI RefSeq annotation files for *M. limosa* that were generated by NCBI’s Eukaryotic Genome Annotation Pipeline. Genome-wide methylation calls for each species were generated from PacBio HiFi data used for genome assembly. Reads retaining raw methylation tags (MM/ML) were extracted from BAM files as FASTQ using samtools fastq (*69*), then realigned to the corresponding assembly with minimap2 (*68*) with methylation tags retained.

Alignments were merged and indexed with samtools and 5-methylcytosine calls at CpG sites were generated from the merged alignments using modkit (pileup with traditional presets) (*70*). Regulatory regions were predicted genome-wide for both species using MethylSeekR (*44*), a tool which segments methylation data into unmethylated regions (UMRs) corresponding to candidate promoters and low-methylation regions (LMRs) corresponding to candidate distal regulatory elements. Partially methylated regions were identified for each species using segmentPMDs () and genome-wide UMR/LMR segmentation was performed using segmentUMRsLMRs () with a methylation cutoff of 0.5. We intersected UMR calls with gene models to predict promoters within 1kbp of transcription start sites (TSS).

Predicted proteins from the EGAPx pipeline for *E. stoutii* and *M. limosa* were searched against the Pfam-A dataset using HMMER (hmmscan) (*41*) and the resulting output was used to extract domain accessions and alignment coordinates. Proteins were classified as mucins if they contained at least one of four domains with a domain E-value < 1 × 10^−10^: Von Willebrand D (VWD, PF00094), Von Willebrand C (PF00093), cysteine-rich/Cys-knot (PF00007), or sperm protein, enterokinase, and agrin domain (SEA, PF01390) (*15*). The resulting core mucin gene sets for each assembly were held constant throughout all subsequent analyses.

### Repeat library construction and assembly annotation

To annotate repetitive sequences within the *M. limosa* and *E. stoutii* genomes, we performed *de novo* repeat family classification within each assembly using RepeatModeler v2.0.9 (*34*). LTR retroposons were identified separately to overcome stalling of the LTR structural module.

LTRharvest (*71*) was run on 5 Mbp windows that overlapped by 100 kbp so that elements spanning a window edge were not lost. A 25-minute limit for computational time per window was imposed so that a single challenging region did not stall pipeline completion (1.3% of *M. limosa* and 6.0% of *E. stoutii* sequences were excluded). Candidates were further filtered with LTR_retriever v2.9.0 (*72*) to identify those with full LTR structures (these were preferentially kept over redundant RepeatModeler families). Given that RepeatModeler annotates tandem arrays poorly, tandem repeat sequences were instead identified using TideCluster v1.22.4 (*35*, *73*, *74*) and the consensus sequences for these clusters were added to the library as satellites.

Upon pooling of the two libraries, we reduced the number of redundancies in annotations by preferentially keeping overlapping tandem array annotations from TideCluster over RepeatModeler. Specifically, candidate models from RepeatModeler with at least 80% tandem repeat sequence from the shared library were removed and models with 20-80% tandem content were trimmed to their longest non-tandem region. Second, we used cd-hit-est v4.8.1 (75) to find models that were ≥ 80% identical, keeping the longest of the models as the representative. We then performed an all-vs-all BLASTN search (v2.17.0) (76) to remove models where an alternative model covered ≥ 80% of it at ≥ 80% identity, thereby reducing the library size from 9,348 to 4,602 models. The M. limosa and E. stoutii genomes were annotated with the resulting final library using RepeatMasker v4.2.4 (36) in sensitive mode. To remove overlapping alignments, we assigned each base to its single highest-scoring alignment (CpG-adjusted, 1% bins).

Numerous models remained as unknown (no class assigned) or LTR/unknown (LTR structure found but no subfamily assigned) that could have come from divergent families lacking close relatives. We therefore attempted reclassification via a scan of conserved transposon protein domains using TEsorter v1.5.1 (REXdb metazoa v3.1) (*77*). Given that a match to a single domain can occur through weak similarity, we determined minimal thresholds for calls by testing TESorter on models already successfully classified by RepeatModeler or LTR_retriever. TEsorter made a call on 544 test models and agreed 95.6% of the time with the existing broad class (LTR, LINE, DNA transposon, or other). Agreement increased with the number of supporting domains (93.0% for one domain [n = 287], 98.0% for two [n = 102], and 98.7% for three or more [n = 155]). We therefore required one domain for LTR/unknown models relabelling (since LTR_retriever previously gave structural evidence), two for unknown models, and three or more for all other classes. This reduced the combined Unknown and LTR/unknown fraction from 34.6% to 26.1% in the *M. limosa* genome and from 38.3% to 35.6% in *E. stoutii*. To characterize the unclassified sequence that remained, we intersected the final library with TideCluster tandem arrays and with the coding sequences per species, using classified transposon families as a baseline. The remaining unclassified sequences are not explained by these methods and minimally overlap tandem arrays (under 3% for both species) and coding sequence (under 0.3% for both species).

To test if repeat content meaningfully differed between the M. limosa and E. stoutii assemblies, we resampled chromosome-scale units (scaffolds ≥ 50 Mbp plus randomly pooled groups of the remaining scaffolds) and performed permutation testing. We tested differences in the genome fraction of each repeat class, and in overall class composition, with 10,000 permutations of units between genomes, and calculated 95% confidence intervals from 10,000 bootstrap resamples of units. Class-level p-values were Holm-adjusted, and results were consistent using 20-Mbp windows.

### Transcriptomic analysis of hagfish slime gland, skin, barbel, and gut

For *M. limosa* and *E. stoutii* separately, RNA-seq reads from slime gland, skin, and barbel were aligned to their respective genome assemblies using Spliced Transcripts Alignment to a Reference (STAR) (*78*) and gene-level counts were generated using featureCounts (*79*). Genes with 10 or fewer total counts were removed from further analysis. Variance-stabilizing transformation (VST) was applied using DESeq2 (*80*) in blind model (without conditioning on tissue) and principal component analysis was performed on the 2,000 most variable genes by row variant using the prcomp() function in R without additional scaling. Differential expression of slime gland versus skin per species was assessed using DESeq2 with the model ∼ individual + tissue to account for inter-individual variation. The resulting expression tables were merged with Pfam domain annotations to identify upregulated mucins in the slime gland.

To identify mucins enriched in hagfish gut tissue, we compared expression across foregut, midgut, and hindgut relative to slime gland and skin in *E. stoutii* and *M. limosa*. Because only a single sample per tissue and individual were collected, we used a descriptive differential-counts approach in lieu of standard differential expression (which would be underpowered). DESeq2 size-factor estimation was used to normalize for differences in sequencing depth across samples, followed by variance-stabilizing transformation (VST) to generate normalized, homoscedastic expression values. Consistent with previous analyses, genes with 10 or fewer total counts were removed. For each gene, normalized expression was averaged across the three gut tissues and compared to the mean of slime gland and skin expression using a ratio of gut_fc = (gut_mean + 1)/ (nongut_mean + 1), with a pseudocount added to avoid division by zero.

### Locus-specific curation and liftover between species

Multi-track locus figures comparing *E. stoutii* regional alignments with *M. limosa* were generated using Gviz (*81*). For each species, tracks included gene models from the EGAPx annotations, tissue-specific RNA-seq coverage (slime gland, skin, and barbel), CpG methylation data (described previously), GC content, and MethylSeekR predicted promoters (described previously). Gene models were colored by mucin domain content using the same Pfam/HMMER domain classification method described above.

For loci where multiple annotated transcripts appeared to represent fragments of a single gene, transcript start sites (TSS) were first defined using the outermost 5’ exon boundary across fragments. If the annotated TSS was inconsistent with the nearest predicted promoter, a corrected TSS was identified through manual inspection. Fragmented gene models were merged by connecting the terminal exon of one transcript to the initial exon of the adjacent transcript. If two gene fragments in close proximity produced a single, uninterrupted open read frame when their adjoining exons were connected, we merged them into a single curated model.

Sequence similarity between candidate mucin orthologs was assessed by pairwise alignment of the non-VNTR protein-coding sequences from *E. stoutii* and *M. limosa* using minimap2 liftover. Percent identity was calculated for inclusion and exclusion of gaps. For MUCΦ and MUCχ, dN/dS were calculated using codon alignments (excluding the VNTR domains) from Biopython’s Bio.codonalign (*82*). Protein BLAT was used to find the chromosome 16 mucin gene cluster from *E. stoutii* in the *M. limosa*, *E. atami*, and *E. burgeri* assemblies. The number of assembly gaps in this syntenic region within each species was calculated using seqtk (*83*).

### Transcription factor motif analysis

To identify candidate transcription factor (TF) binding sites within the predicted promoters of MUCΣ, MUCχ, and MUCΦ, we scanned each promoter in *E. stoutii* with FIMO (*46*) (MEME suite v5.5.5 (*84*)) against the JASPAR CORE vertebrates non-redundant motif database (*85*), using a match p-value threshold of p < 1 × 10^−4^. Motif matches were retained as significant at a false discovery rate of q < 0.05 (computed with FIMO’s Benjamini-Hochberg correction). For each motif and promoter combination, only the lowest q-value match was retained. We did not perform these same analyses for the orthologous mucins in *M. limosa* due to incomplete gene model annotations.

We next tested the significance of the co-occurrence and physical proximity of the JUN (MA0488.2) and POU2F1::SOX (MA1962.1) motifs within the *E. stoutii* MUCΦ promoter through shuffling permutation testing. Specifically, FIMO constructed log-odds position weight matrices from the corresponding JASPAR2024 position frequency matrices using a pseudocount of 0.1 and a background nucleotide composition of A/T = 0.275 and C/G = 0.225 (FIMO estimate for this dataset). For a 349 bp window centered on the JUN/POU2F1/SOX2 cluster, we identified the best scoring match for each motif on both strands, took the best score genome-wide across strand and position for each motif, and measured the gap between the centers for two best-scoring matches. We then generated 10,000 dinucleotide-shuffled sequences of the same window, preserving the dinucleotide composition of the original sequence (Euler-circuit shuffling algorithm (*86*)), and rescored each shuffled sequence for both motifs using the same method.

Empirical p-values were calculated as the proportions of shuffled sequences in which both motifs achieved scores at or above the observed values and a gap at or below the observed gap.

To address whether this result reflected post hoc selection of a single motif pair, we extended the permutation testing to all pairwise combinations of the 19 motifs that were significant (q < 0.05) in the full *E. stoutii* MUCΦ promoter (171 total pairs), using 2,000 dinucleotide-shuffled sequences of the promoter generated once and reused across all tests. P-values were corrected for multiple hypothesis testing using the Benjamini-Hochberg procedure. We then determined whether the JUN/POU2F1::SOX2 score and proximity combination occurred elsewhere in *E. stoutii* by chance by taking all predicted promoter regions and extracting windows of the MUCΦ promoter size (8,672 bp). Each window was scanned for both motifs and the empirical p-value was calculated as the proportion of real promoter windows (n = 103,277) meeting the joint score-and-proximity criterion.

For the gut-specific mucin MUCΩ, we conversely restricted promoter motif analysis to *M. limosa* because the orthologous locus in *E. stoutii* was incompletely annotated. We performed the same motif scanning procedures and shuffling permutations as before to identify significantly represented motifs and any co-occurrences of motifs (n = 231 pairs) in close proximity within the promoter region.

### Vertebrate secreted mucin phylogenetics

To construct the vertebrate secreted mucin phylogeny, N-termini sequences, including VWD domain repeats, or query sequences from human mucin proteins (AGR44427.1, MUC5AC; NP_002449.2, mucin-5B; NP_002448.5, mucin-2) were used in BLAST (*76*) searches (evalue 0.00000001, –max_target_seqs 15) against 30 RefSeq (*87*) proteome datasets sampled from species representing the phylogenetic span of vertebrate diversity. These included new data from three hagfish species and non-vertebrate outgroups (table S16). Sequences obtained from BLAST (*76*) were concatenated into a single file, processed with cd-hit (*75*) to remove redundant sequences and (-c 1.0, –n 5) and aligned using mafft (*88*) (-auto). The initial topology was estimated using IQTREEv(*89*) under the MFP (*90*) model setting. The resulting tree was interpreted based on annotated human sequences. Our initial topology (fig. S3) included otogellin and other non-mucin clades in a strongly supported sister clade to the secretory mucins (MUC5, MUC2, MUC6, and MUC19). Based on this, we pruned the secretory mucin sequences from the larger alignment, realigned with mafft (-linsi) and estimated the topology using IQTREE under the MFP model setting. The root of the vertebrate secretory mucin tree was identified using NOTUNG (*91*).

### Identification of tandem repeat motifs in hagfish mucins

Following phylogenetic mucin reclassification, we delineated the tandem repeat (TR) regions of MUC19Φ, MUC19χ, MUC19Σ, and MUCΩ using InterProScan-anchored WxxW/CysD domain boundaries where available, or regions of ≥50% combined proline, serine, and threonine content. Within each TR region, repeat unit length was determined by scanning k-mer frequencies across a range of window sizes and identification of the length at which a single motif dominated. Individual repeat copies were then extracted by greedy, non-overlapping scanning against the consensus motif (≤35% mismatch tolerance) and per-position amino acid frequencies were used to generate sequencing logo plots.

### Amino acid composition and theoretical isoelectric point analysis

For MUC19Φ, MUC19χ, MUC19Σ, amino acid composition was calculated as the percentage of each residue type relative to total protein length. To enable direct comparison with amino acid composition data reported for purified hagfish slime mucin by Salo et al. (*12*), which was obtained by acid hydrolysis and therefore cannot distinguish aspartate from asparagine or glutamate from glutamine, aspartate and asparagine counts were combined and glutamate and glutamine counts were combined prior to comparison. Theoretical isoelectric points were calculated from each predicted amino acid sequence using the ProtParam algorithm (*92*) as implemented in Biopython’s Bio.SeqUtils.ProtParam (*82*) module, which estimates isoelectric point as the pH at which a protein’s net charge is zero based on a standard set of side-chain pKa values.

### Glycoproteomics

Following light desalting via 30 kDA MWCO spin filtration (3× washes with 300 µL ammonium bicarbonate), approximately 200 µg of protein from the mucosal fraction of *E. stoutii* slime was reduced with 5 mM dithiothreitol (45 minutes at 50°C) and alkylated with 12 mM iodoacetamide (45 minutes at 25°C in the dark). Samples were brought to 100 µL in ammonium bicarbonate and digested sequentially, first with the O-glycoprotease ImpA (*93*) (37°C overnight), followed by heat inactivation (100°C) and digestion with trypsin (1:50 enzyme to substrate ratio at 37°C for 16 hours). Digests were filtered prior to LC-MS/MS analysis.

Samples (5 µL) were analyzed on a Vanquish Neo LC system coupled to a Thermo Ascend Orbitrap mass spectrometer using a 15 cm nano-LC column (75 µm internal diameter, 3 µm C18 particles) and a 180 minute gradient (1-55% of 80% acetonitrile in 0.1% formic acid). Precursor ion scans were acquired at 120k resolution with a 3 s duty cycle and precursors were fragmented by HCD at 30% collision energy.

Data were analyzed using Byonic (*94*). Protein identification was performed by searching against predicted proteins derived from the *E. stoutii* genome assembly annotation.

Glycopeptide searches were performed iteratively, with an initial search incorporating variable modifications for neutral and sialylated O-glycans and a follow-up search incorporating sulfation as an additional modification for glycans and serine/threonine residues. Diagnostic oxonium ions (m/z 204 for HexNAc, m/z 284 for sulfo-HexNAc, and m/z 292/274 for sialic acid) were used to manually screen raw MS/MS spectra for glycopeptide populations, including a distinct set of glycopeptides not recovered by the initial search parameters (*95*). High-resolution, accurate-mass measurement was used to distinguish sulfation (+79.957 Da) from the isobarically similar mass shift expected for phosphorylation (+79.966 Da)(*96*).

### Glycopeptide mapping and classification

To determine whether the recovered glycopeptides derived from MUC19Φ or its paralog MUC19χ, we compared each identified peptide sequence against the full-length curated protein sequences using exact substring matching. Peptides matching only one paralog’s sequence were classified as diagnostic for that paralog, peptides matching both paralogs were classified as shared/non-diagnostic, and peptides matching neither were flagged for manual review.

Glycopeptides mapping to MUC19Φ were classified by O-glycan core type based on monosaccharide composition and followed standard mucin-type O-glycan biosynthetic nomenclature (Tn antigen, Core 1, Core 2, and Extended Core 2) (*97*), with neutral, sialylated, and sulfated variants distinguished by the presence of NeuAc or sulfate modifications. HexNAc (2) is mass-ambiguous and could represent a single linear Core 3 glycan or two independent Tn antigens at separate sites (2×Tn). This distinction could not be resolved from intact glycopeptide mass alone.

### Use of Claude for data visualization and pipeline development

Claude (Anthropic, claude.ai, Sonnet 5.5/Opus 4.7) was used for coding assistance and general data visualization in R v4.3.2. All content was reviewed and verified by the authors, who take full responsibility for the accuracy of the final manuscript.

## DATA AND CODE AVAILABILITY

The *Eptatretus stoutii* genome assembly and its EGAPx gene annotation have been deposited in NCBI GenBank under BioProject PRJNA1563651 (BioSample ID SAMN65381692). The underlying raw sequencing data used for the assembly (including PacBio HiFi, Oxford Nanopore ultra-long, and Arima Hi-C reads from ovary tissue) have been deposited in the NCBI Sequence Read Archive under the same BioProject (SRR42190104, SRR42190103, SRR42190099, SRR42190098, SRR42190097, SRR42190096, SRR42190095, SRR42190094, SRR42190093, SRR42190092, SRR42190102, SRR42190101, SRR42190100). The PacBio HiFi data are provided as unaligned BAM files retaining 5mC methylation tags. The 3’ poly (A)-primed gut RNA-seq data for *E. stoutii* and *M. limosa* are deposited under PRJNA1563651 (SRR42163090, SRR42163088, SRR42163083, SRR42163085, SRR42163084, SRR42163087, SRR42163081, SRR42163089, SRR42163082, SRR42163086). The paired-end RNA-seq data used for genome annotation and differential expression analyses were previously deposited in the SRA (accessions listed in table S6). The *M. limosa* assembly and annotation used for comparison are available from NCBI under GCF_040869285.1. CpG methylation calls, MethylSeekR predicted promoters/regulatory elements, and repeat class annotation for both genomes are deposited in Zenodo at 10.5281/zenodo.24957831. Custom scripts used for analyses in this paper are publicly available at https://github.com/plendere/hagfish_slime_genomics.

## AUTHOR CONTRIBUTIONS

E.G.P., J.J.S., D.C.P., E.E.E., and D.S.F. conceived and planned the experiments. A.L. and D.S.F. performed animal husbandry and tissue collection. K.M.M., M.A., and K.H. performed whole genome sequencing for *E. stoutii*. E.G.P., K.M.M., and P.C.D. assembled the *E. stoutii* genome and performed QC. General analysis and methods development was conceived and performed by E.G.P., J.J.S., D.C.P., E.E.E., and D.S.F. E.G.P., K.D. and D.C.P. performed RNA-sequencing. S.S., S.A.H., and P.A. performed the glycoproteomics experiments. E.G.P. and D.S.F. wrote the manuscript, with edits and reviews from all authors.

## ETHICS DECLARATIONS

E.E.E. is a scientific advisory board (SAB) member of Variant Bio Inc. All other authors declare no competing interests.

## Supporting information

Supplemental pdf (figures + small tables)

## ACKNOWLEDGEMENTS

We thank Tonia Brown for assistance in editing this manuscript. Research reported in this publication was supported, in part, by the U.S. National Human Genome Research Institute of the National Institutes of Health (NIH) under Award Number HG002385 to E.E.E, by the National Science Foundation (NSF) through the GlycoMIP Materials Innovation Platform, DMR-1933525 and the BioFoundry for Glycoscience Resources, Education, and Training (BioF:GREAT; Award Number 2400220), and by the NSF through Award Number IOS-2529016 to D.S.F. The content is solely the responsibility of the authors and does not necessarily represent the official views of the NIH or NSF. E.E.E. is an investigator of the Howard Hughes Medical Institute.

## SUPPLEMENTARY INFORMATION

See figs. S1 to S9 and tables S1 to S20.

## REFERENCES

1. F. Marlétaz, N. Timoshevskaya, V. A. Timoshevskiy, E. Parey, O. Simakov, D. Gavriouchkina, M. Suzuki, K. Kubokawa, S. Brenner, J. J. Smith, D. S. Rokhsar, The hagfish genome and the evolution of vertebrates. Nature 627, 811–820 (2024).

2. V. Zintzen, C. D. Roberts, M. J. Anderson, A. L. Stewart, C. D. Struthers, E. S. Harvey, Hagfish predatory behaviour and slime defence mechanism. Sci. Rep. 1, 131 (2011).

3. S. Boggett, J.-L. Stiles, A. P. Summers, D. S. Fudge, Flaccid skin protects hagfishes from shark bites. J. R. Soc. Interface 14, 20170765 (2017).

4. C. R. Freedman, D. S. Fudge, Hagfish Houdinis: biomechanics and behavior of squeezing through small openings. J. Exp. Biol. 220, 822–827 (2017).

5. W. A. Haney, A. J. Clark, T. A. Uyeno, Characterization of body knotting behavior used for escape in a diversity of hagfishes. J. Zool. 310, 261–272 (2020).

6. D. S. Fudge, N. Levy, S. Chiu, J. M. Gosline, Composition, morphology and mechanics of hagfish slime. J. Exp. Biol. 208, 4613–4625 (2005).

7. D. S. Fudge, K. H. Gardner, V. T. Forsyth, C. Riekel, J. M. Gosline, The Mechanical Properties of Hydrated Intermediate Filaments: Insights from Hagfish Slime Threads. Biophys. J. 85, 2015–2027 (2003).

8. R. H. Ewoldt, T. M. Winegard, D. S. Fudge, Non-linear viscoelasticity of hagfish slime. Int. J. Non-Linear Mech. 46, 627–636 (2011).

9. T. M. Winegard, D. S. Fudge, Deployment of hagfish slime thread skeins requires the transmission of mixing forces via mucin strands. J. Exp. Biol. 213, 1235–1240 (2010).

10. E. A. Koch, R. H. Spitzer, R. B. Pithawalla, D. A. Parry, An unusual intermediate filament subunit from the cytoskeletal biopolymer released extracellularly into seawater by the primitive hagfish (Eptatretus stoutii). J. Cell Sci. 107 **(Pt** **11**), 3133–3144 (1994).

11. S. W. Downing, R. H. Spitzer, W. L. Salo, J. S. Downing, L. J. Saidel, E. A. Koch, Threads in the Hagfish Slime Gland Thread Cells: Organization, Biochemical Features, and Length. Science 212, 326–328 (1981).

12. W. L. Salo, S. W. Downing, W. A. Lidinsky, W. H. Gallagher, R. H. Spitzer, E. A. Koch, Fractionation of Hagfish Slime Gland Secretions: Partial Characterization of the Mucous Vesicle Fraction. Prep. Biochem. 13, 103–135 (1983).

13. M. C. Rose, J. A. Voynow, Respiratory Tract Mucin Genes and Mucin Glycoproteins in Health and Disease. Physiol. Rev. 86, 245–278 (2006).

14. J. Perez-Vilar, R. L. Hill, The structure and assembly of secreted mucins. J. Biol. Chem. 274, 31751–31754 (1999).

15. T. Lang, G. C. Hansson, T. Samuelsson, Gel-forming mucins appeared early in metazoan evolution. Proc. Natl. Acad. Sci. 104, 16209–16214 (2007).

16. E. G. Plender, T. Prodanov, P. Hsieh, E. Nizamis, W. T. Harvey, A. Sulovari, K. M. Munson, E. J. Kaufman, W. K. O’Neal, P. N. Valdmanis, T. Marschall, J. D. Bloom, E. E. Eichler, Structural and genetic diversity in the secreted mucins MUC5AC and MUC5B. Am. J. Hum. Genet. 111, 1700–1716 (2024).

17. E. G. Plender, T. Prodanov, J. Lin, I. Wong, J. Wertz, W. W. Gordon, M. J. Bamshad, K. M. Munson, W. K. O’Neal, J. D. Bloom, H. P. R. Consortium, T. Marschall, E. E. Eichler, Complex structural variation, phylogeny, and disease associations of the mucin pangenome. medRxiv [Preprint] (2026). 10.64898/2026.07.01.26356476.

18. J. J. Smith, Myxine limosa genome assembly (GCA_040869285.1), National Center for Biotechnology Information (NCBI) (2024).

19. B. Fernholm, M. Norén, S. O. Kullander, A. M. Quattrini, V. Zintzen, C. D. Roberts, H.-K. Mok, C.-H. Kuo, Hagfish phylogeny and taxonomy, with description of the new genus Rubicundus (Craniata, Myxinidae). J. Zool. Syst. Evol. Res. 51, 296–307 (2013).

20. A. Hay-Schmidt, I. R. Wolf, O. Berry, F. Marlétaz, The genome sequence of the Hagfish, Myxine glutinosa Linnaeus, 1758 (Myxiniformes: Myxinidae). Wellcome Open Res. 10, 537 (2025).

21. D. Yu, Y. Ren, M. Uesaka, A. J. S. Beavan, M. Muffato, J. Shen, Y. Li, I. Sato, W. Wan, J. W. Clark, J. N. Keating, E. M. Carlisle, R. P. Dearden, S. Giles, E. Randle, R. S. Sansom, R. Feuda, J. F. Fleming, F. Sugahara, C. Cummins, M. Patricio, W. Akanni, S. D’Aniello, C. Bertolucci, N. Irie, C. Alev, G. Sheng, A. de Mendoza, I. Maeso, M. Irimia, B. Fromm, K. J. Peterson, S. Das, M. Hirano, J. P. Rast, M. D. Cooper, J. Paps, D. Pisani, S. Kuratani, F. J. Martin, W. Wang, P. C. J. Donoghue, Y. E. Zhang, J. Pascual-Anaya, Hagfish genome elucidates vertebrate whole-genome duplication events and their evolutionary consequences. *Nat*. Ecol. Evol. 8, 519–535 (2024).

21. Eptatretus burgeri genome assembly Ebu_testis_v1, *NCBI*. https://www.ncbi.nlm.nih.gov/datasets/genome/GCF_056783735.1/.

23. Y. Nakai, S. Kubota, S. Kohno, Chromatin diminution and chromosome elimination in four Japanese hagfish species. Cytogenet. Cell Genet. 56, 196–198 (1991).

24. E. A. Koch, R. H. Spitzer, R. B. Pithawalla, F. A. Castillos, L. J. Wilson, The hagfish oocyte at late stages of oogenesis: structural and metabolic events at the micropylar region. Tissue Cell 25, 259–273 (1993).

25. A. Rhie, S. A. McCarthy, O. Fedrigo, J. Damas, G. Formenti, S. Koren, M. Uliano-Silva, W. Chow, A. Fungtammasan, J. Kim, C. Lee, B. J. Ko, M. Chaisson, G. L. Gedman, L. J. Cantin, F. Thibaud-Nissen, L. Haggerty, I. Bista, M. Smith, B. Haase, J. Mountcastle, S. Winkler, S. Paez, J. Howard, S. C. Vernes, T. M. Lama, F. Grutzner, W. C. Warren, C. N. Balakrishnan, D. Burt, J. M. George, M. T. Biegler, D. Iorns, A. Digby, D. Eason, B. Robertson, T. Edwards, M. Wilkinson, G. Turner, A. Meyer, A. F. Kautt, P. Franchini, H. W. Detrich, H. Svardal, M. Wagner, G. J. P. Naylor, M. Pippel, M. Malinsky, M. Mooney, M. Simbirsky, B. T. Hannigan, T. Pesout, M. Houck, A. Misuraca, S. B. Kingan, R. Hall, Z. Kronenberg, I. Sović, C. Dunn, Z. Ning, A. Hastie, J. Lee, S. Selvaraj, R. E. Green, N. H. Putnam, I. Gut, J. Ghurye, E. Garrison, Y. Sims, J. Collins, S. Pelan, J. Torrance, A. Tracey, J. Wood, R. E. Dagnew, D. Guan, S. E. London, D. F. Clayton, C. V. Mello, S. R. Friedrich, P. V. Lovell, E. Osipova, F. O. Al-Ajli, S. Secomandi, H. Kim, C. Theofanopoulou, M. Hiller, Y. Zhou, R. S. Harris, K. D. Makova, P. Medvedev, J. Hoffman, P. Masterson, K. Clark, F. Martin, K. Howe, P. Flicek, B. P. Walenz, W. Kwak, H. Clawson, M. Diekhans, L. Nassar, B. Paten, R. H. S. Kraus, A. J. Crawford, M. T. P. Gilbert, G. Zhang, B. Venkatesh, R. W. Murphy, K.-P. Koepfli, B. Shapiro, W. E. Johnson, F. Di Palma, T. Marques-Bonet, E. C. Teeling, T. Warnow, J. M. Graves, O. A. Ryder, D. Haussler, S. J. O’Brien, J. Korlach, H. A. Lewin, K. Howe, E. W. Myers, R. Durbin, A. M. Phillippy, E. D. Jarvis, Towards complete and error-free genome assemblies of all vertebrate species. Nature 592, 737–746 (2021).

26. E. P. Sokolov, An improved method for DNA isolation from mucopolysaccharide-rich molluscan tissues. J. Molluscan Stud. 66, 573–575 (2000).

27. S. Boughattas, D. Albatesh, A. Al-Khater, B. W. Giraldes, A. A. Althani, F. M. Benslimane, Whole genome sequencing of marine organisms by Oxford Nanopore Technologies: Assessment and optimization of HMW-DNA extraction protocols. Ecol. Evol. 11, 18505–18513 (2021).

28. H. Cheng, G. T. Concepcion, X. Feng, H. Zhang, H. Li, Haplotype-resolved de novo assembly using phased assembly graphs with hifiasm. Nat. Methods 18, 170–175 (2021).

29. X. Zeng, Z. Yi, X. Zhang, Y. Du, Y. Li, Z. Zhou, S. Chen, H. Zhao, S. Yang, Y. Wang, G. Chen, Chromosome-level scaffolding of haplotype-resolved assemblies using Hi-C data without reference genomes. Nat. Plants 10, 1184–1200 (2024).

30. A. Rhie, B. P. Walenz, S. Koren, A. M. Phillippy, Merqury: reference-free quality, completeness, and phasing assessment for genome assemblies. Genome Biol. 21, 245 (2020).

31. compleasm: a faster and more accurate reimplementation of BUSCO | Bioinformatics | Oxford Academic. https://academic.oup.com/bioinformatics/article/39/10/btad595/7284108.

32. J. J. Smith, N. Timoshevskaya, C. Ye, C. Holt, M. C. Keinath, H. J. Parker, M. E. Cook, J. E. Hess, S. R. Narum, F. Lamanna, H. Kaessmann, V. A. Timoshevskiy, C. K. M. Waterbury, C. Saraceno, L. M. Wiedemann, S. M. C. Robb, C. Baker, E. E. Eichler, D. Hockman, T. Sauka-Spengler, M. Yandell, R. Krumlauf, G. Elgar, C. T. Amemiya, The sea lamprey germline genome provides insights into programmed genome rearrangement and vertebrate evolution. Nat. Genet. 50, 270–277 (2018).

33. S. Nurk, B. P. Walenz, A. Rhie, M. R. Vollger, G. A. Logsdon, R. Grothe, K. H. Miga, E. E. Eichler, A. M. Phillippy, S. Koren, HiCanu: accurate assembly of segmental duplications, satellites, and allelic variants from high-fidelity long reads. Genome Res. 30, 1291–1305 (2020).

34. J. M. Flynn, R. Hubley, C. Goubert, J. Rosen, A. G. Clark, C. Feschotte, A. F. Smit, RepeatModeler2 for automated genomic discovery of transposable element families. Proc. Natl. Acad. Sci. U. S. A. 117, 9451–9457 (2020).

35. P. Novak, kavonrtep/TideCluster, (2026); https://github.com/kavonrtep/TideCluster.

36. N. Chen, Using RepeatMasker to identify repetitive elements in genomic sequences. Curr. Protoc. Bioinforma. **Chapter** 4, Unit 4.10 (2004).

37. C. G. Sotero-Caio, R. N. Platt, A. Suh, D. A. Ray, Evolution and Diversity of Transposable Elements in Vertebrate Genomes. Genome Biol. Evol. 9, 161–177 (2017).

38. Animal Genome Size Database:: Home. https://www.genomesize.com/.

39. B. Song, baoxingsong/AnchorWave, (2026); https://github.com/baoxingsong/AnchorWave.

40. ncbi, GitHub – ncbi/egapx: Eukaryotic Genome Annotation Pipeline-External caller scripts and documentation, *GitHub*. https://github.com/ncbi/egapx.

41. EddyRivasLab/hmmer, The Eddy/Rivas Laboratory (2026); https://github.com/EddyRivasLab/hmmer.

42. Y. Zeng, D. C. Plachetzki, K. Nieders, H. Campbell, M. Cartee, M. S. Pankey, K. Guillen, D. Fudge, Epidermal threads reveal the origin of hagfish slime. eLife 12, e81405 (2023).

43. Extraordinary creatures: hagfishes. J. Exp. Biol. 229, jeb252071 (2026).

44. L. Burger, D. Gaidatzis, D. Schübeler, M. B. Stadler, Identification of active regulatory regions from DNA methylation data. Nucleic Acids Res. 41, e155 (2013).

45. M. Nei, T. Gojobori, Simple methods for estimating the numbers of synonymous and nonsynonymous nucleotide substitutions. Mol. Biol. Evol. 3, 418–426 (1986).

46. C. E. Grant, T. L. Bailey, W. S. Noble, FIMO: scanning for occurrences of a given motif. Bioinformatics 27, 1017–1018 (2011).

47. D. H. Tompkins, V. Besnard, A. W. Lange, S. E. Wert, A. R. Keiser, A. N. Smith, R. Lang, J. A. Whitsett, Sox2 Is Required for Maintenance and Differentiation of Bronchiolar Clara, Ciliated, and Goblet Cells. PLOS ONE 4, e8248 (2009).

48. E. Shaulian, M. Karin, AP-1 as a regulator of cell life and death. Nat. Cell Biol. 4, E131–136 (2002).

49. T. Lang, S. Klasson, E. Larsson, M. E. V. Johansson, G. C. Hansson, T. Samuelsson, Searching the Evolutionary Origin of Epithelial Mucus Protein Components-Mucins and FCGBP. Mol. Biol. Evol. 33, 1921–1936 (2016).

50. T. A. Springer, von Willebrand factor, Jedi knight of the bloodstream. Blood 124, 1412– 1425 (2014).

51. C. A. Whittaker, R. O. Hynes, Distribution and evolution of von Willebrand/integrin A domains: widely dispersed domains with roles in cell adhesion and elsewhere. Mol. Biol. Cell 13, 3369–3387 (2002).

52. R. Bansil, B. S. Turner, Mucin structure, aggregation, physiological functions and biomedical applications. Curr. Opin. Colloid Interface Sci. 11, 164–170 (2006).

53. L. Taylor, G. Chaudhary, G. Jain, A. Lowe, A. Hupe, A. Negishi, Y. Zeng, R. H. Ewoldt, D. S. Fudge, Mechanisms of gill-clogging by hagfish slime. J. R. Soc. Interface 20, 20220774 (2023).

54. G. Lamblin, S. Degroote, J. M. Perini, P. Delmotte, A. Scharfman, M. Davril, J. M. Lo-Guidice, N. Houdret, V. Dumur, A. Klein, P. Rousse, Human airway mucin glycosylation: a combinatory of carbohydrate determinants which vary in cystic fibrosis. Glycoconj. J. 18, 661– 684 (2001).

55. Y.-M. She, X. Li, T. D. Cyr, Remarkable Structural Diversity of *N* –Glycan Sulfation on Influenza Vaccines. Anal. Chem. 91, 5083–5090 (2019).

56. A. Konstantinidi, R. Nason, T. Čaval, L. Sun, D. M. Sørensen, S. Furukawa, Z. Ye, R. Vincentelli, Y. Narimatsu, S. Y. Vakhrushev, H. Clausen, Exploring the glycosylation of mucins by use of O-glycodomain reporters recombinantly expressed in glycoengineered HEK293 cells. J. Biol. Chem. 298, 101784 (2022).

57. J. E. Herr, T. M. Winegard, M. J. O’Donnell, P. H. Yancey, D. S. Fudge, Stabilization and swelling of hagfish slime mucin vesicles. J. Exp. Biol. 213, 1092–1099 (2010).

58. J. E. Herr, A. M. Clifford, G. G. Goss, D. S. Fudge, Defensive slime formation in Pacific hagfish requires Ca2+– and aquaporin-mediated swelling of released mucin vesicles. J. Exp. Biol. 217, 2288–2296 (2014).

59. D. S. Fudge, S. N. Ferraro, S. A. Siwiecki, A. Hupé, G. Jain, A New Model of Hagfish Slime Mucous Vesicle Stabilization and Deployment. Langmuir 36, 6681–6689 (2020).

60. Y. Chen, Y. H. Zhao, T. B. Kalaslavadi, E. Hamati, K. Nehrke, A. D. Le, D. K. Ann, R. Wu, Genome-Wide Search and Identification of a Novel Gel-Forming Mucin *MUC19/Muc19* in Glandular Tissues. Am. J. Respir. Cell Mol. Biol. 30, 155–165 (2004).

61. J. C. Lukesh, M. J. Palte, R. T. Raines, A potent, versatile disulfide-reducing agent from aspartic acid. J. Am. Chem. Soc. 134, 4057–4059 (2012).

62. G. Logsdon, HMW gDNA purification and ONT ultra-long-read data generation V.3. (2022).

63. S. S. P. Rao, M. H. Huntley, N. C. Durand, E. K. Stamenova, I. D. Bochkov, J. T. Robinson, A. L. Sanborn, I. Machol, A. D. Omer, E. S. Lander, E. L. Aiden, A 3D map of the human genome at kilobase resolution reveals principles of chromatin looping. Cell 159, 1665–1680 (2014).

64. S. Chen, Ultrafast one-pass FASTQ data preprocessing, quality control, and deduplication using fastp. iMeta 2, e107 (2023).

65. N. C. Durand, J. T. Robinson, M. S. Shamim, I. Machol, J. P. Mesirov, E. S. Lander, E. L. Aiden, Juicebox Provides a Visualization System for Hi-C Contact Maps with Unlimited Zoom. Cell Syst. 3, 99–101 (2016).

66. C. D. Brownstein, T. J. Near, Colonization of the ocean floor by jawless vertebrates across three mass extinctions. BMC Ecol. Evol. 24, 79 (2024).

67. S. Kohno, S. Kubota, Y. Nakai, “Chromatin Diminution and Chromosome Elimination in Hagfishes” in The Biology of Hagfishes, J. M. Jørgensen, J. P. Lomholt, R. E. Weber, H. Malte, Eds. (Springer Netherlands, Dordrecht, 1998; 10.1007/978-94-011-5834-3_6), pp. 81–100.

68. H. Li, Minimap2: pairwise alignment for nucleotide sequences. Bioinformatics 34, 3094– 3100 (2018).

69. H. Li, B. Handsaker, A. Wysoker, T. Fennell, J. Ruan, N. Homer, G. Marth, G. Abecasis, R. Durbin, 1000 Genome Project Data Processing Subgroup, The Sequence Alignment/Map format and SAMtools. Bioinformatics 25, 2078–2079 (2009).

70. nanoporetech/modkit, Oxford Nanopore Technologies (2026); https://github.com/nanoporetech/modkit.

71. D. Ellinghaus, S. Kurtz, U. Willhoeft, LTRharvest, an efficient and flexible software for de novo detection of LTR retrotransposons. BMC Bioinformatics 9, 18 (2008).

72. S. Ou, N. Jiang, LTR_retriever: A Highly Accurate and Sensitive Program for Identification of Long Terminal Repeat Retrotransposons. Plant Physiol. 176, 1410–1422 (2018).

73. P. Novák, L. Ávila Robledillo, A. Koblížková, I. Vrbová, P. Neumann, J. Macas, TAREAN: a computational tool for identification and characterization of satellite DNA from unassembled short reads. Nucleic Acids Res. 45, e111 (2017).

74. Y. Gao, B. Liu, Y. Wang, Y. Xing, TideHunter: efficient and sensitive tandem repeat detection from noisy long-reads using seed-and-chain. Bioinformatics 35, i200–i207 (2019).

75. L. Fu, B. Niu, Z. Zhu, S. Wu, W. Li, CD-HIT: accelerated for clustering the next-generation sequencing data. Bioinformatics 28, 3150–3152 (2012).

76. C. Camacho, G. Coulouris, V. Avagyan, N. Ma, J. Papadopoulos, K. Bealer, T. L. Madden, BLAST+: architecture and applications. BMC Bioinformatics 10, 421 (2009).

77. R.-G. Zhang, G.-Y. Li, X.-L. Wang, J. Dainat, Z.-X. Wang, S. Ou, Y. Ma, TEsorter: An accurate and fast method to classify LTR-retrotransposons in plant genomes. Hortic. Res. 9, uhac017 (2022).

78. A. Dobin, C. A. Davis, F. Schlesinger, J. Drenkow, C. Zaleski, S. Jha, P. Batut, M. Chaisson, T. R. Gingeras, STAR: ultrafast universal RNA-seq aligner. Bioinformatics 29, 15–21 (2013).

79. Y. Liao, G. K. Smyth, W. Shi, featureCounts: an efficient general purpose program for assigning sequence reads to genomic features. Bioinformatics 30, 923–930 (2014).

80. M. I. Love, W. Huber, S. Anders, Moderated estimation of fold change and dispersion for RNA-seq data with DESeq2. Genome Biol. 15, 550 (2014).

81. F. Hahne, R. Ivanek, Visualizing Genomic Data Using Gviz and Bioconductor. Methods Mol. Biol. 1418, 335–351 (2016).

82. P. J. A. Cock, T. Antao, J. T. Chang, B. A. Chapman, C. J. Cox, A. Dalke, I. Friedberg, T. Hamelryck, F. Kauff, B. Wilczynski, M. J. L. de Hoon, Biopython: freely available Python tools for computational molecular biology and bioinformatics. Bioinformatics 25, 1422–1423 (2009).

83. H. Li, lh3/seqtk, (2026); https://github.com/lh3/seqtk.

84. T. L. Bailey, M. Boden, F. A. Buske, M. Frith, C. E. Grant, L. Clementi, J. Ren, W. W. Li, W. S. Noble, MEME SUITE: tools for motif discovery and searching. Nucleic Acids Res. 37, W202–208 (2009).

85. I. Rauluseviciute, R. Riudavets-Puig, R. Blanc-Mathieu, J. A. Castro-Mondragon, K. Ferenc, V. Kumar, R. B. Lemma, J. Lucas, J. Chèneby, D. Baranasic, A. Khan, O. Fornes, S. Gundersen, M. Johansen, E. Hovig, B. Lenhard, A. Sandelin, W. W. Wasserman, F. Parcy, A. Mathelier, JASPAR 2024: 20th anniversary of the open-access database of transcription factor binding profiles. Nucleic Acids Res. 52, D174–D182 (2024).

86. S. F. Altschul, B. W. Erickson, Significance of nucleotide sequence alignments: a method for random sequence permutation that preserves dinucleotide and codon usage. Mol. Biol. Evol. 2, 526–538 (1985).

87. T. Goldfarb, V. K. Kodali, S. Pujar, V. Brover, B. Robbertse, C. M. Farrell, D.-H. Oh, A. Astashyn, O. Ermolaeva, D. Haddad, W. Hlavina, J. Hoffman, J. D. Jackson, V. S. Joardar, D. Kristensen, P. Masterson, K. M. McGarvey, R. McVeigh, E. Mozes, M. R. Murphy, S. S. Schafer, A. Souvorov, B. Spurrier, P. K. Strope, H. Sun, A. R. Vatsan, C. Wallin, D. Webb, J. R. Brister, E. Hatcher, A. Kimchi, W. Klimke, A. Marchler-Bauer, K. D. Pruitt, F. Thibaud-Nissen, T. D. Murphy, NCBI RefSeq: reference sequence standards through 25 years of curation and annotation. Nucleic Acids Res. 53, D243–D257 (2025).

88. K. Katoh, D. M. Standley, MAFFT Multiple Sequence Alignment Software Version 7: Improvements in Performance and Usability. Mol. Biol. Evol. 30, 772–780 (2013).

89. L.-T. Nguyen, H. A. Schmidt, A. von Haeseler, B. Q. Minh, IQ-TREE: A Fast and Effective Stochastic Algorithm for Estimating Maximum-Likelihood Phylogenies. Mol. Biol. Evol. 32, 268– 274 (2015).

90. S. Kalyaanamoorthy, B. Q. Minh, T. K. Wong, A. von Haeseler, L. S. Jermiin, ModelFinder: Fast Model Selection for Accurate Phylogenetic Estimates. Nat. Methods 14, 587–589 (2017).

91. K. Chen, D. Durand, M. Farach-Colton, NOTUNG: a program for dating gene duplications and optimizing gene family trees. J. Comput. Biol. A J. Comput. Mol. Cell Biol. 7, 429–447 (2000).

92. B. Bjellqvist, G. J. Hughes, C. Pasquali, N. Paquet, F. Ravier, J. C. Sanchez, S. Frutiger, D. Hochstrasser, The focusing positions of polypeptides in immobilized pH gradients can be predicted from their amino acid sequences. Electrophoresis 14, 1023–1031 (1993).

93. S. Vainauskas, H. Guntz, E. McLeod, C. McClung, C. Ruse, X. Shi, C. H. Taron, A Broad-Specificity O-Glycoprotease That Enables Improved Analysis of Glycoproteins and Glycopeptides Containing Intact Complex O-Glycans. Anal. Chem. 94, 1060–1069 (2022).

94. M. Bern, Y. J. Kil, C. Becker, Byonic: advanced peptide and protein identification software. Curr. Protoc. Bioinforma. **Chapter** 13, 13.20.1–13.20.14 (2012).

95. A. Halim, U. Westerlind, C. Pett, M. Schorlemer, U. Rüetschi, G. Brinkmalm, C. Sihlbom, J. Lengqvist, G. Larson, J. Nilsson, Assignment of saccharide identities through analysis of oxonium ion fragmentation profiles in LC-MS/MS of glycopeptides. J. Proteome Res. 13, 6024– 6032 (2014).

96. H. K. Kweon, A. T. Kong, K. E. Hersberger, S. Huang, A. I. Nesvizhskii, Y. Wang, K. Hakansson, P. C. Andrews, Sulfoproteomics Workflow with Precursor Ion Accurate Mass Shift Analysis Reveals Novel Tyrosine Sulfoproteins in the Golgi. J. Proteome Res. 23, 71–83 (2024).

97. I. Brockhausen, H. Schachter, P. Stanley, “O-GalNAc Glycans” in Essentials of Glycobiology, A. Varki, R. D. Cummings, J. D. Esko, H. H. Freeze, P. Stanley, C. R. Bertozzi, G. W. Hart, M. E. Etzler, Eds. (Cold Spring Harbor Laboratory Press, Cold Spring Harbor (NY), ed. 2nd, 2009; http://www.ncbi.nlm.nih.gov/books/NBK1896/).

