## Supplemental pdf (figures + small tables) for "Multi-omic characterization of the glycoprotein component in hagfish defensive slime"

*Corresponding author. Email: fudge@chapman.edu


**The PDF file includes:**

Figs. S1 to S9

Tables S1 to S20

**Other Supplementary Material for this manuscript includes the following:**

Tables S3 to S5, S7 to S14, S16, and S19 (separate Excel files; the captions are given in this file)

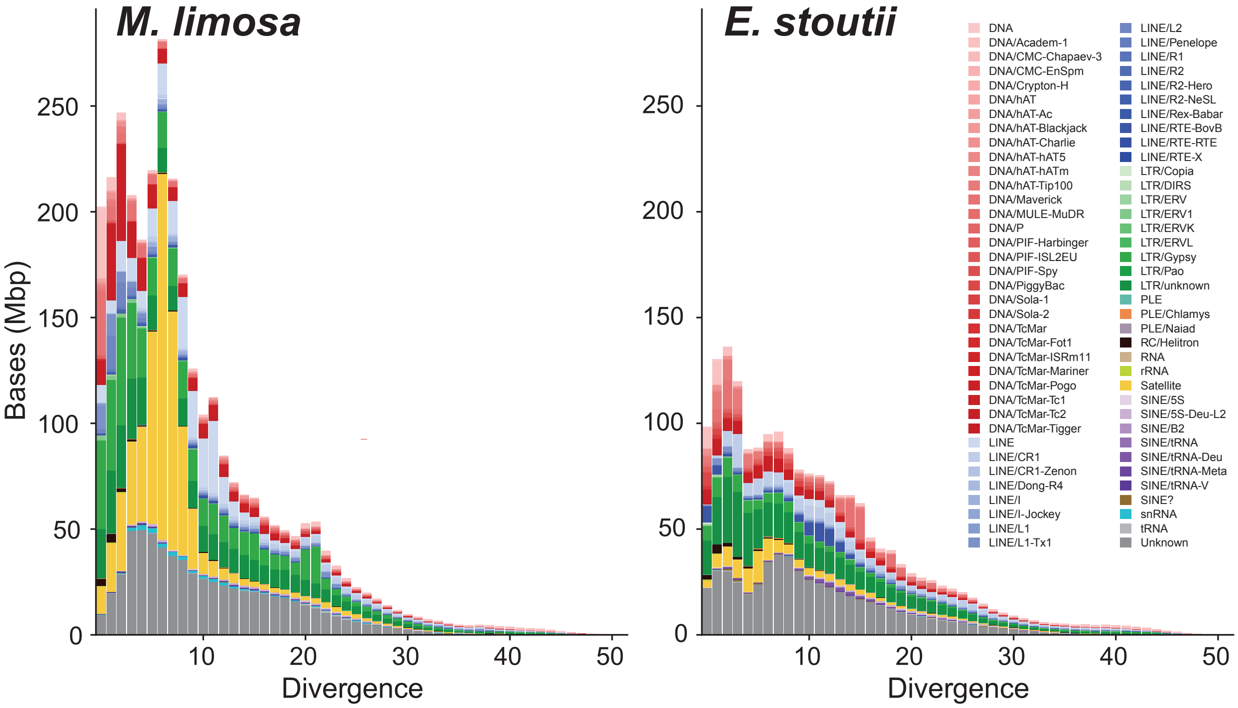


**Fig. S1. Repeat divergence landscapes for *Myxine limosa* and *Eptatretus stoutii*.** Histograms of non-redundant repeat size (Mbp) per genome at each level of divergence from the consensus, colored by repeat class and family. Satellite and unclassified (unknown) repeats are included; simple repeats are excluded. Satellite divergence reflects similarity among repeat arrays. For the other repeat classes, lower divergence indicates more recent activity.

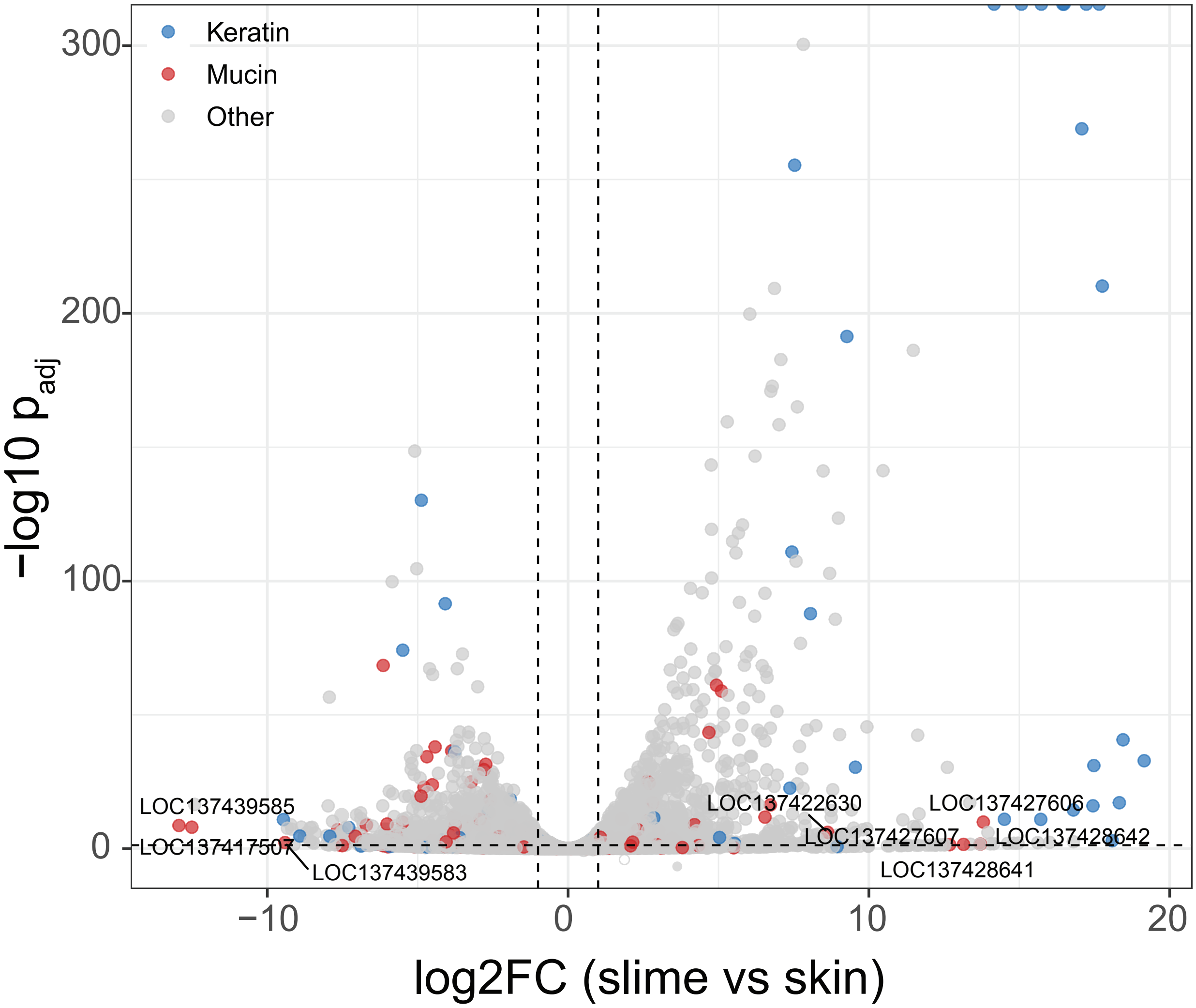


**Fig. S2. Volcano plot of slime gland vs. skin differential expression in *M. limosa*.** Genes were annotated with Pfam domains and designated as keratins, mucins, or other. Gene names are shown for all predicted mucins with $|\log_2 FC| > 8$ and adjusted $P < 0.05$ (five higher in slime gland, three higher in skin). Dashed lines indicate $\log_2 FC = \pm 1$ and adjusted $P = 0.05$.

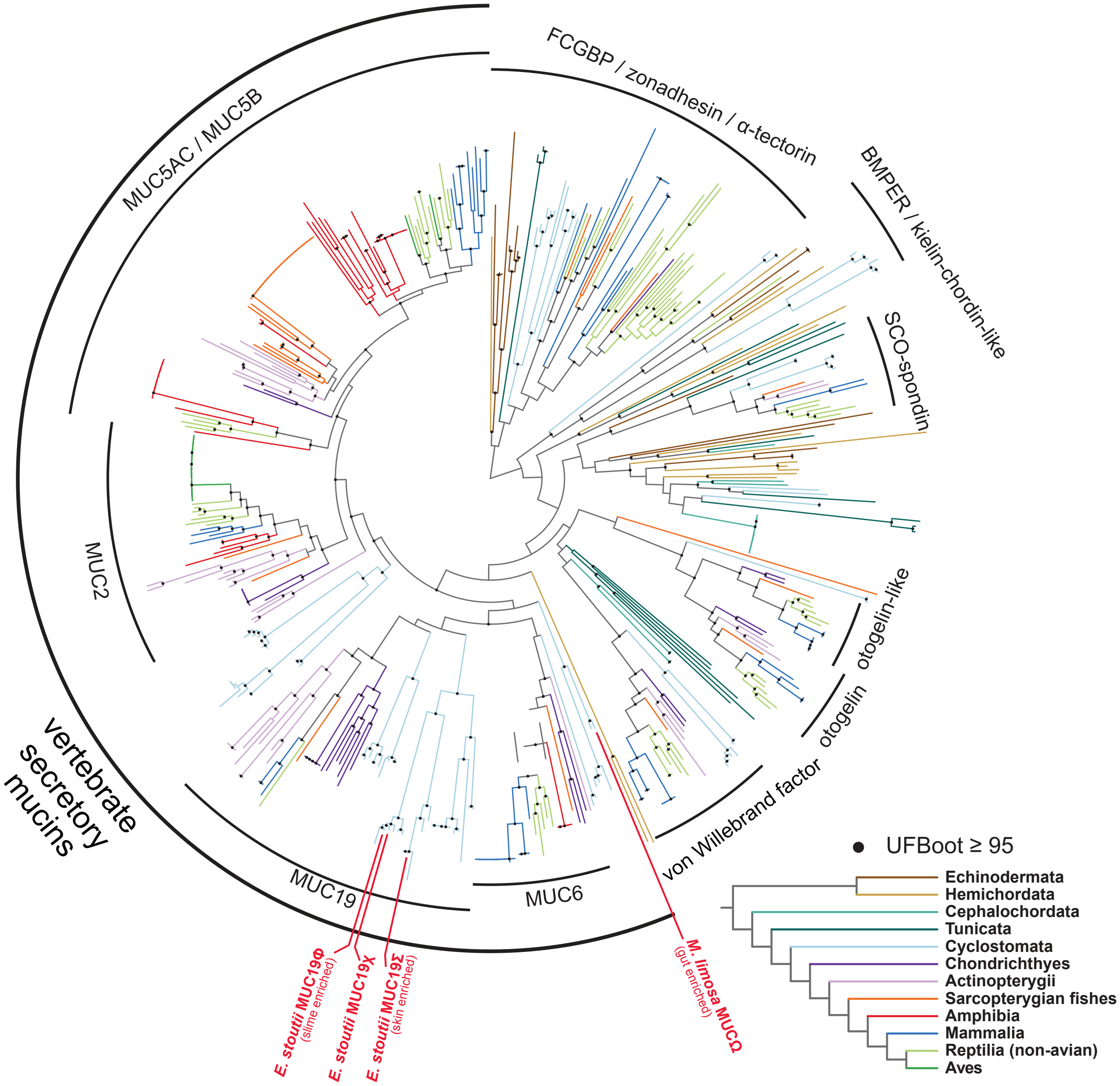


**Fig. S3. Phylogeny of the secreted mucin and von Willebrand factor D-domain protein superfamily.** The tree includes 491 protein sequences from 30 species, including four deuterostome outgroups (echinoderm, hemichordate, cephalochordate, and tunicate). Branches are colored by taxonomic group, and black dots denote ultrafast bootstrap (UFBoot) support ≥ 95. Red labels denote the four hagfish mucins characterized in this study. The tree is rooted on the branch separating the FCGBP/zonadhesin/α-tectorin clade from all other families.

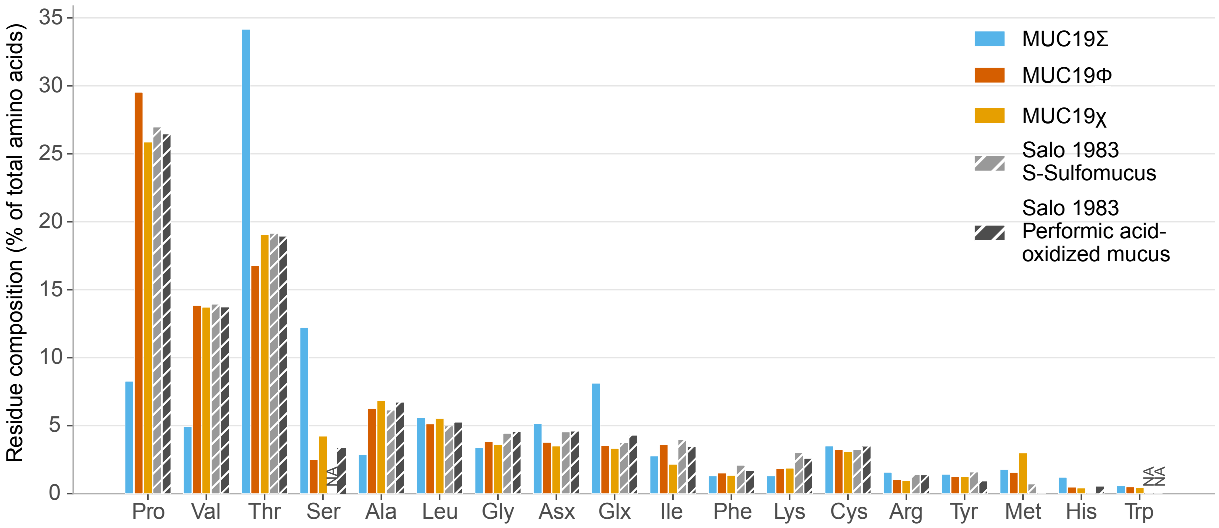


**Fig. S4. Amino acid composition of *E. stoutii* MUC19Φ, MUC19χ, and MUC19Σ compared with that reported for hagfish slime mucin.** Percent composition of the 18 detectable amino acids in MUC19Φ, MUC19χ, and MUC19Σ, relative to the compositions of S-sulfomucus and performic acid–oxidized mucus reported by Salo *et al.* (12). Amino acids not assayed by Salo *et al.* are marked NA. Asx, aspartate plus asparagine; Glx, glutamate plus glutamine.

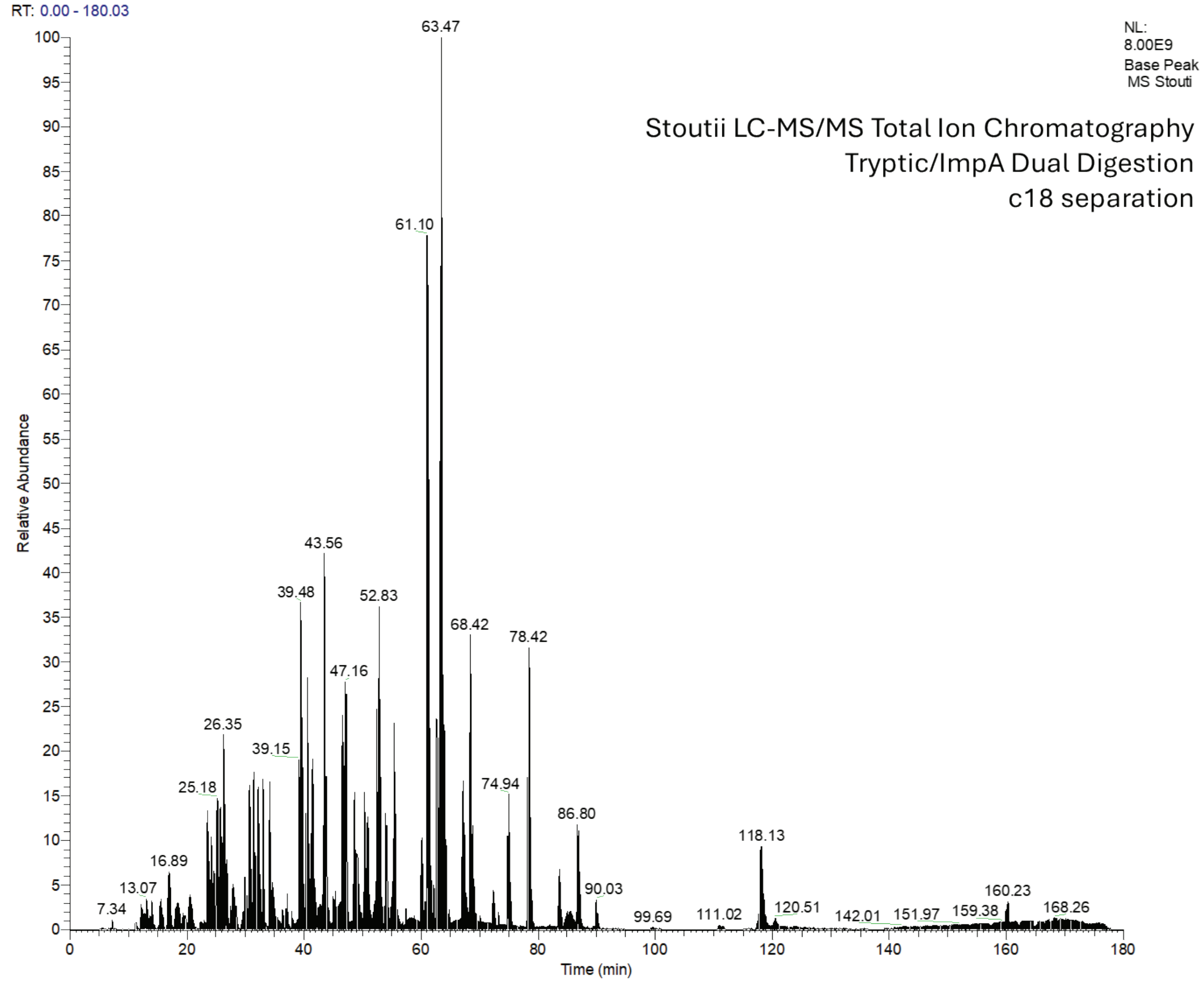


**Fig. S5. Total ion chromatogram of *E. stoutii* slime digested with trypsin and ImpA.** LC–MS/MS with C18 separation over a 180-min run. Relative abundance is normalized to the base peak (NL $8.00 \times 10^9$); numbers above peaks are retention times (min). ImpA, O-glycoprotease.

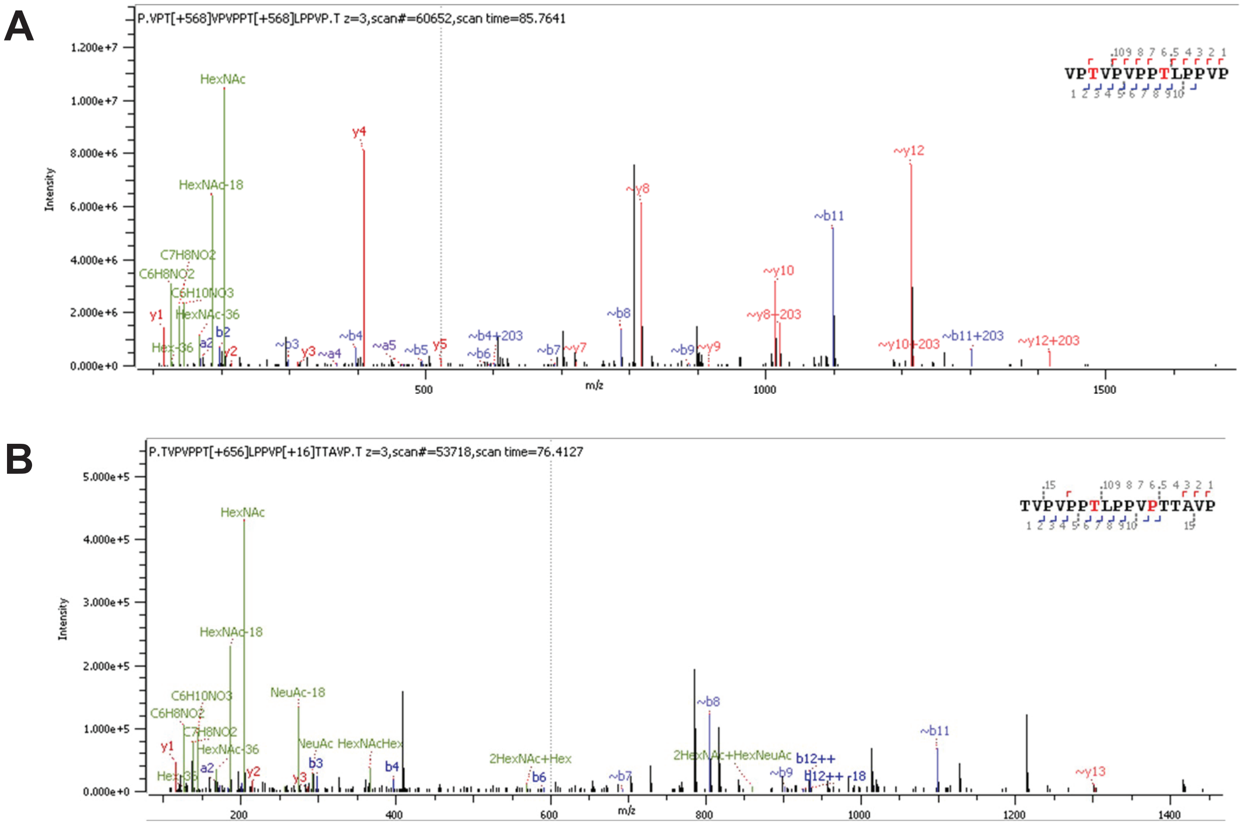


**Fig. S6. MS/MS annotations of a neutral and a sialylated glycopeptide.** (**A**) Neutral glycopeptide VPTVPVPPTLPPVP carrying two HexNAc(2)Hex(1) glycans (+568 Da each; $z$ = 3). (**B**) Sialylated glycopeptide TVPVPPTLPPVPTTAVP carrying HexNAc(1)Hex(1)NeuAc(1) (+656 Da) and a +16 Da modification (hydroxyproline; $z$ = 3). Oxonium ions at *m/z* 292 and 274 in (B) confirm that the glycopeptide contains sialic acid.

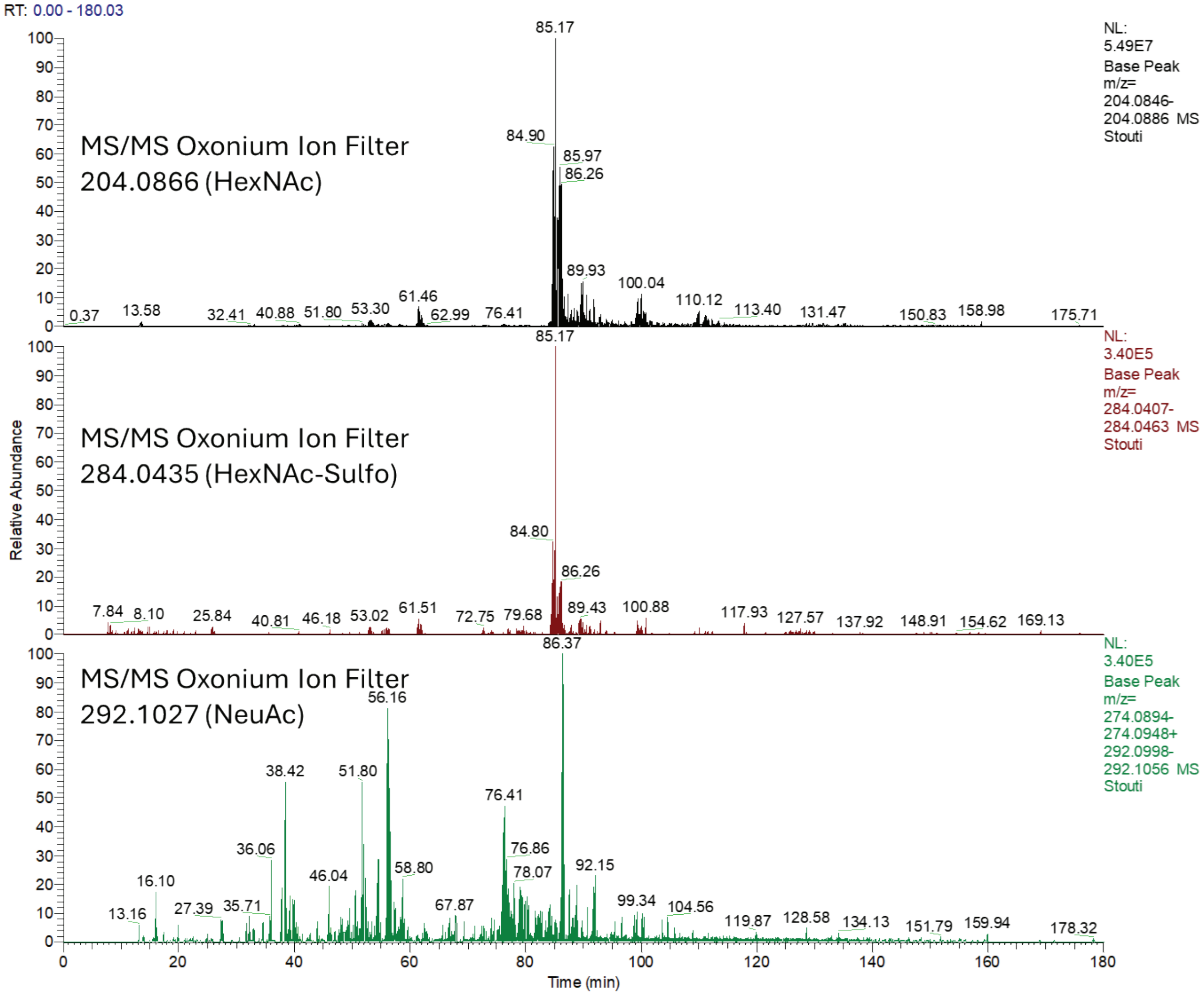


**Fig. S7. Oxonium ion filter traces for *E. stoutii* slime showing three glycopeptide signatures.** Extracted-ion traces for MS/MS oxonium ions at *m/z* 204.0866 (HexNAc), 284.0435 (sulfo-HexNAc), and 292.1027 (NeuAc; the trace also includes the NeuAc – $H_2O$ ion at *m/z* 274.0921). Numbers above peaks are retention times (min).

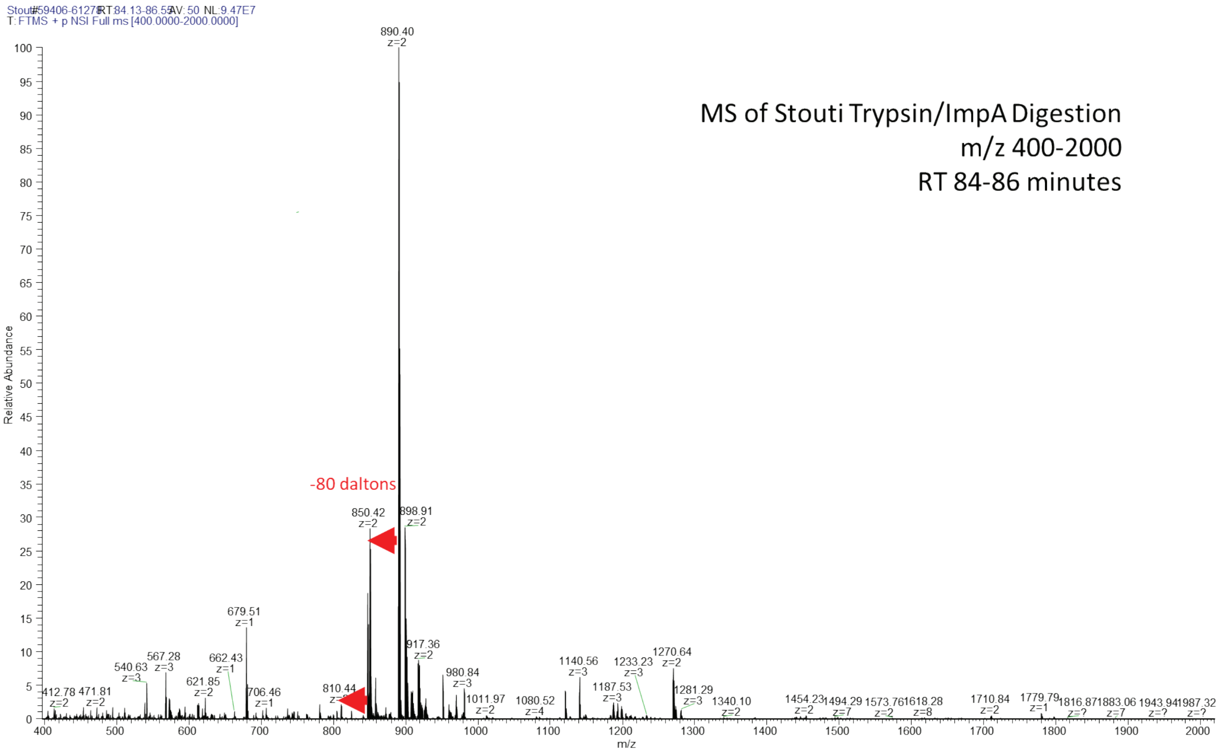


**Fig. S8. Full-scan MS of *E. stoutii* slime digested with trypsin and ImpA.** Spectrum at retention time 84–86 min (*m/z* 400–2000). Red arrows indicate peaks spaced 80 Da apart (for example, *m/z* 890.40 and 850.42 at $z = 2$), consistent with the presence or absence of a sulfate group (79.957 Da).

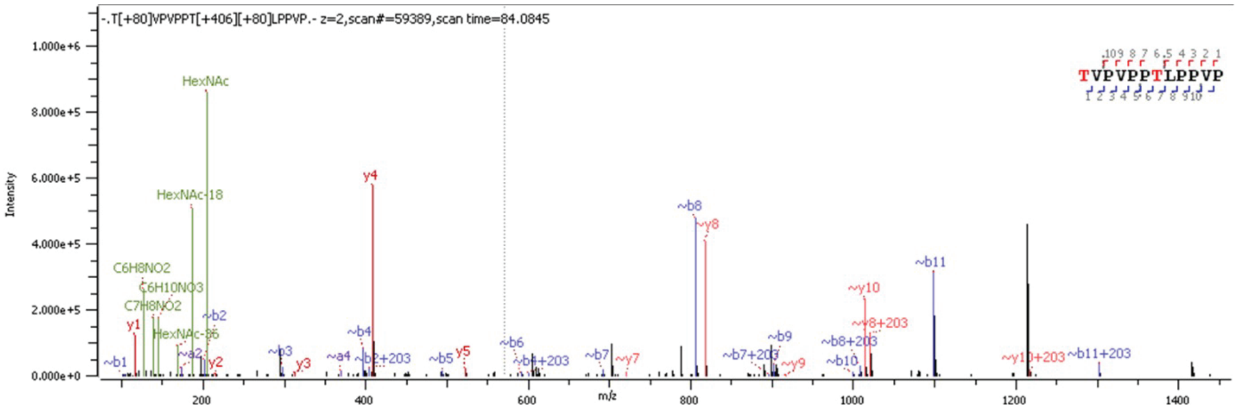


**Fig. S9. Example MS/MS annotation of a sulfated glycopeptide from *E. stoutii* slime mucin MUC19Φ.** The peptide TVPVPPTLPPVP carries a sulfate on Thr1 and HexNAc(2) plus a sulfate on Thr7 (+80 Da, and +406 Da and +80 Da; $z$ = 2).

### Table S1. Sequencing statistics of the raw reads used to assemble the *E. stoutii* genome.

Summary statistics for each Oxford Nanopore (ONT), PacBio HiFi and Hi-C sequencing run. Sequences, number of reads; Total bases, summed read length; Min., Mean and Max., minimum, mean and maximum read length; Q1, Median and Q3, read-length quartiles; N50, read N50; N50 reads, number of reads at least as long as the N50; Q20 and Q30, percentage of bases with Phred quality ≥ 20 and ≥ 30; Mean Q, mean Phred quality; GC, percentage of G and C bases. For Hi-C, the run number indicates the library (1 or 2) and the decimal the read of the pair (.1, .2).

| Data type | Run | Sequences | Total bases | Min. (bp) | Mean (bp) | Max. (bp) | Q1 (bp) | Median (bp) | Q3 (bp) | N50 (bp) | N50 reads | Q20 (%) | Q30 (%) | Mean Q | GC (%) |
|---|---|---|---|---|---|---|---|---|---|---|---|---|---|---|---|
| ONT | 1 | 87,246 | 3,045,112,287 | 25 | 34,902.6 | 1,932,081 | 927 | 2,735 | 21,610 | 210,152 | 3,509 | 7.96 | 6.31 | 3.99 | 42.91 |
| ONT | 2 | 82,277 | 3,845,855,621 | 16 | 46,742.8 | 1,902,781 | 1,028 | 3,394 | 27,987 | 287,312 | 3,418 | 4.82 | 3.18 | 3.95 | 44.65 |
| ONT | 3 | 13,230 | 520,416,075 | 96 | 39,336.1 | 1,783,735 | 1,005 | 2,612.5 | 20,840 | 274,840 | 459 | 5.67 | 4.11 | 3.88 | 43.44 |
| ONT | 4 | 93,261 | 2,966,554,801 | 1 | 31,809.2 | 2,050,913 | 798 | 1,821 | 14,477 | 241,101 | 2,933 | 3.91 | 2.50 | 3.78 | 42.98 |
| ONT | 5 | 119,823 | 3,722,087,785 | 14 | 31,063.2 | 1,953,611 | 886.5 | 2,066 | 14,673 | 220,208 | 4,182 | 4.38 | 2.67 | 3.68 | 43.51 |
| ONT | 6 | 9,499 | 308,658,600 | 71 | 32,493.8 | 2,116,888 | 825 | 2,083 | 16,405 | 219,800 | 340 | 3.96 | 2.60 | 3.74 | 42.16 |
| ONT | 7 | 135,523 | 5,373,330,728 | 45 | 39,648.8 | 2,031,536 | 1,236 | 5,028 | 29,003 | 202,563 | 6,137 | 18.96 | 16.17 | 4.79 | 45.57 |
| ONT | 8 | 167,833 | 4,630,179,962 | 11 | 27,588.0 | 2,020,178 | 906 | 3,059 | 19,662 | 159,807 | 6,519 | 12.89 | 10.70 | 4.33 | 44.04 |
| PacBio | 1 | 2,729,533 | 54,189,476,885 | 104 | 19,853.0 | 60,601 | 16,829 | 19,066 | 22,137 | 19,923 | 17,925 | 96.09 | 90.52 | 23.30 | 42.98 |
| PacBio | 2 | 2,306,796 | 45,791,222,502 | 71 | 19,850.6 | 60,399 | 16,843 | 19,075 | 22,137 | 19,929 | 17,594 | 95.68 | 89.66 | 22.84 | 42.77 |
| PacBio | 3 | 2,123,918 | 40,809,696,769 | 83 | 19,214.3 | 61,511 | 16,629 | 18,547 | 21,279 | 19,238 | 16,092 | 96.49 | 91.68 | 23.66 | 43.06 |
| HiC | 1.1 | 379,967,465 | 55,095,282,425 | 145 | 145.0 | 145 | 145 | 145 | 145 | 145 | 1 | 96.36 | 90.06 | 25.72 | 44.42 |
| HiC | 1.2 | 379,967,465 | 55,095,282,425 | 145 | 145.0 | 145 | 145 | 145 | 145 | 145 | 1 | 94.93 | 87.20 | 24.42 | 45.13 |
| HiC | 2.1 | 345,051,419 | 50,032,455,755 | 145 | 145.0 | 145 | 145 | 145 | 145 | 145 | 1 | 96.79 | 91.32 | 26.24 | 44.28 |
| HiC | 2.2 | 345,051,419 | 50,032,455,755 | 145 | 145.0 | 145 | 145 | 145 | 145 | 145 | 1 | 95.87 | 89.70 | 25.29 | 44.74 |

**Table S2. Statistics of the filtered ONT reads used for genome assembly.**

Statistics of the eight ONT runs in Table S1 after read filtering (minimum read length 5 kb; see Materials and Methods). Columns are as defined in Table S1.

| Data type | Run | Sequences | Total bases | Min. (bp) | Mean (bp) | Max. (bp) | Q1 (bp) | Median (bp) | Q3 (bp) | N50 (bp) | N50 reads | Q20 (%) | Q30 (%) | Mean Q | GC (%) |
|---|---|---|---|---|---|---|---|---|---|---|---|---|---|---|---|
| ONT_filtered | 1 | 8,440 | 331,222,794 | 5,002 | 39,244.4 | 988,715 | 10,623.5 | 21,489.5 | 46,703.5 | 68,315 | 1,239 | 67.19 | 55.44 | 12.05 | 49.86 |
| ONT_filtered | 2 | 6,067 | 295,598,709 | 5,004 | 48,722.4 | 1,673,647 | 10,922.5 | 23,163 | 53,893.5 | 98,738 | 711 | 55.19 | 38.66 | 10.70 | 57.02 |
| ONT_filtered | 3 | 1,004 | 49,098,816 | 5,018 | 48,903.2 | 1,029,503 | 10,861.5 | 23,819 | 58,343 | 92,195 | 129 | 54.28 | 41.19 | 10.80 | 54.39 |
| ONT_filtered | 4 | 4,010 | 204,658,093 | 5,003 | 51,036.9 | 1,461,652 | 10,808 | 23,243 | 54,458 | 107,822 | 438 | 49.01 | 33.78 | 9.73 | 57.25 |
| ONT_filtered | 5 | 5,191 | 273,762,763 | 5,005 | 52,738.0 | 1,042,384 | 10,962 | 23,266 | 57,484 | 111,988 | 579 | 48.43 | 32.71 | 9.73 | 56.22 |
| ONT_filtered | 6 | 425 | 20,231,840 | 5,033 | 47,604.3 | 802,117 | 11,930 | 24,445 | 53,004 | 89,240 | 55 | 51.68 | 36.33 | 10.11 | 58.68 |
| ONT_filtered | 7 | 29,277 | 1,306,731,949 | 5,001 | 44,633.4 | 1,866,033 | 11,814 | 24,339 | 51,660 | 79,040 | 4,060 | 73.03 | 63.74 | 13.20 | 47.07 |
| ONT_filtered | 8 | 30,196 | 772,798,053 | 5,000 | 25,592.7 | 1,186,136 | 10,429.5 | 18,591 | 31,257 | 34,199 | 5,822 | 72.16 | 61.35 | 13.00 | 48.55 |

#### Table S3. Gene-level BUSCO results for the *E. stoutii* and *M. limosa* assemblies. (separate Excel file: Table_S3.xlsx)

Recovery of conserved single-copy orthologs (OrthoDB v12 BUSCO marker sets for Eukaryota, Metazoa and Vertebrata) in the *E. stoutii* and *M. limosa* genome assemblies, as reported by compleasm. One row per marker match. The data sheet has 8,930 rows and 10 columns.

#### Table S4. Pfam protein domain annotations of the predicted *E. stoutii* proteome. (separate Excel file: Table_S4.xlsx)

Pfam-A domains identified in the predicted *E. stoutii* proteins with HMMER (hmmscan). One row per domain hit. The data sheet has 111,216 rows and 9 columns.

Mucin candidates: proteins with a VWD, VWC or SEA hit (domain E-value $< 1 \times 10^{-10}$).

#### Table S5. Pfam protein domain annotations of the predicted *M. limosa* proteome. (separate Excel file: Table_S5.xlsx)

Pfam-A domains identified in the predicted *M. limosa* proteins with HMMER (hmmscan). One row per domain hit. The data sheet has 121,062 rows and 9 columns.

Mucin candidates: proteins with a VWD, VWC or SEA hit (domain E-value $< 1 \times 10^{-10}$).

### Table S6. RNA-seq datasets used in this study.

Paired-end RNA-seq libraries from *E. stoutii* and *M. limosa* deposited in the NCBI Sequence Read Archive (SRA). X marks libraries used for genome annotation and for differential expression analysis. Spots, millions of spots (read pairs); Bases, gigabases sequenced; Size, size of the SRA run as listed in the SRA.

| SRA run | Species | Individual | Tissue | Library type | Spots (M) | Bases (Gbp) | Size (Gbp) | Genome annotation | Differential expression |
|---|---|---|---|---|---|---|---|---|---|
| SRR22512566 | *E. stoutii* | 4 | barbel | paired-end | 26.2 | 7.9 | 2.3 | X | X |
| SRR22512568 | *E. stoutii* | 4 | barbel | paired-end | 20.3 | 6.1 | 1.8 | X | X |
| SRR22512590 | *E. stoutii* | 2 | barbel | paired-end | 33.6 | 10.1 | 3.1 | X | X |
| SRR22512591 | *E. stoutii* | 2 | barbel | paired-end | 27.9 | 8.4 | 2.6 | X | X |
| SRR22512592 | *E. stoutii* | 2 | barbel | paired-end | 44.0 | 13.2 | 4.1 | X | X |
| SRR22512593 | *E. stoutii* | 2 | barbel | paired-end | 31.2 | 9.4 | 2.9 | X | X |
| SRR22512557 | *E. stoutii* | 6 | eye | paired-end | 22.1 | 6.6 | 2.0 | X | |
| SRR22512558 | *E. stoutii* | 6 | eye | paired-end | 28.6 | 8.6 | 2.5 | X | |
| SRR22512559 | *E. stoutii* | 5 | eye | paired-end | 23.7 | 7.1 | 2.1 | X | |
| SRR22512560 | *E. stoutii* | 5 | eye | paired-end | 20.2 | 6.1 | 1.8 | X | |
| SRR22512567 | *E. stoutii* | 4 | eye | paired-end | 20.8 | 6.2 | 1.8 | X | |
| SRR22512598 | *E. stoutii* | 1 | gill | paired-end | 25.6 | 7.7 | 2.3 | X | |
| SRR22512599 | *E. stoutii* | 1 | gill | paired-end | 28.2 | 8.5 | 2.6 | X | |
| SRR22512597 | *E. stoutii* | 1 | heart | paired-end | 43.1 | 12.9 | 4.0 | X | |
| SRR22512588 | *E. stoutii* | 2 | liver | paired-end | 21.6 | 6.5 | 2.0 | X | |
| SRR22512589 | *E. stoutii* | 2 | liver | paired-end | 29.5 | 8.8 | 2.7 | X | |
| SRR22512594 | *E. stoutii* | 1 | liver | paired-end | 34.6 | 10.4 | 3.3 | X | |
| SRR22512595 | *E. stoutii* | 1 | liver | paired-end | 28.5 | 8.6 | 2.6 | X | |
| SRR22512572 | *E. stoutii* | 2 | skin | paired-end | 30.2 | 9.1 | 2.9 | X | X |
| SRR22512574 | *E. stoutii* | 2 | skin | paired-end | 24.5 | 7.3 | 2.3 | X | X |
| SRR22512575 | *E. stoutii* | 2 | skin | paired-end | 28.9 | 8.7 | 2.7 | X | X |
| SRR22512556 | *E. stoutii* | 6 | slime gland | paired-end | 23.0 | 6.9 | 2.0 | X | X |
| SRR22512561 | *E. stoutii* | 4 | slime gland | paired-end | 29.3 | 8.8 | 2.6 | X | X |
| SRR22512563 | *E. stoutii* | 4 | slime gland | paired-end | 23.8 | 7.2 | 2.1 | X | X |
| SRR22512564 | *E. stoutii* | 4 | slime gland | paired-end | 21.7 | 6.5 | 1.9 | X | X |
| SRR22512565 | *E. stoutii* | 4 | slime gland | paired-end | 22.4 | 6.7 | 2.0 | X | X |
| SRR22512569 | *E. stoutii* | 2 | slime gland | paired-end | 23.9 | 7.2 | 2.2 | X | X |
| SRR22512570 | *E. stoutii* | 2 | slime gland | paired-end | 23.3 | 7.0 | 2.1 | X | X |
| SRR22512571 | *E. stoutii* | 2 | slime gland | paired-end | 27.7 | 8.3 | 2.6 | X | X |
| SRR22512552 | *M. limosa* | 4 | barbel | paired-end | 23.5 | 7.1 | 2.1 | X | X |
| SRR22512553 | *M. limosa* | 3 | barbel | paired-end | 22.8 | 6.8 | 2.0 | X | X |
| SRR22512554 | *M. limosa* | 2 | barbel | paired-end | 31.0 | 9.3 | 2.7 | X | X |
| SRR22512555 | *M. limosa* | 1 | barbel | paired-end | 25.9 | 7.8 | 2.3 | X | X |
| SRR22512548 | *M. limosa* | 3 | skin | paired-end | 23.5 | 7.1 | 2.1 | X | X |
| SRR22512549 | *M. limosa* | 2 | skin | paired-end | 26.5 | 7.9 | 2.3 | X | X |
| SRR22512550 | *M. limosa* | 1 | skin | paired-end | 19.9 | 6.0 | 1.8 | X | X |
| SRR22512545 | *M. limosa* | 3 | slime gland | paired-end | 27.4 | 8.2 | 2.4 | X | X |
| SRR22512547 | *M. limosa* | 1 | slime gland | paired-end | 21.6 | 6.5 | 1.8 | X | X |

#### Table S7. Differential expression between slime gland and skin in *E. stoutii*, with Pfam domain annotations. (separate Excel file: Table_S7.xlsx)

DESeq2 differential expression results (slime gland vs skin, design ~ individual + tissue) for all tested *E. stoutii* genes, with Pfam domain annotations of the encoded proteins. The data sheet has 18,180 rows and 13 columns.

#### Table S8. Exon coordinates of the curated MUC19Φ, MUC19χ and MUC19Σ gene models in the *E. stoutii* genome. (separate Excel file: Table_S8.xlsx)

Coordinates of each exon of the manually curated mucin gene models on *E. stoutii* scaffold group16. The data sheet has 131 rows and 6 columns.

#### Table S9. Curated protein sequences of the four hagfish mucins. (separate Excel file: Table_S9.xlsx)

Manually curated full-length protein sequences of *E. stoutii* MUC19Σ, MUC19Φ and MUC19χ and of *M. limosa* MUCΩ. The data sheet has 4 rows and 4 columns.

#### Table S10. MethylSeekR promoter predictions for annotated transcripts in *M. limosa* and *E. stoutii*. (separate Excel file: Table_S10.xlsx)

Unmethylated regions (UMRs) identified with MethylSeekR from HiFi CpG methylation calls, intersected with annotated transcripts to predict promoters. The data sheet has 80,100 rows and 7 columns.

#### Table S11. Differential expression between slime gland and skin in *M. limosa*, with Pfam domain annotations. (separate Excel file: Table_S11.xlsx)

DESeq2 differential expression results (slime gland vs skin, design ~ individual + tissue) for all tested *M. limosa* genes, with Pfam domain annotations of the encoded proteins. The data sheet has 16,545 rows and 13 columns.

#### Table S12. Transcription factor motif matches in the promoters of *E. stoutii* MUC19Σ, MUC19Φ and MUC19χ. (separate Excel file: Table_S12.xlsx)

FIMO scan of the predicted promoter regions of the three tandem *E. stoutii* mucins against the JASPAR CORE vertebrates non-redundant motif database; matches with $q < 0.05$. The data sheet has 447 rows and 11 columns.

#### Table S13. Gene-level read counts for gut tissues, slime gland and skin in *E. stoutii*. (separate Excel file: Table_S13.xlsx)

Gene-level read counts from 3' poly(A)-primed RNA-seq of foregut, midgut, hindgut, slime gland and skin of *E. stoutii* (one sample per tissue), used to identify gut-enriched mucins. The data sheet has 22,778 rows and 6 columns.

#### Table S14. Gene-level read counts for gut tissues, slime gland and skin in *M. limosa*. (separate Excel file: Table_S14.xlsx)

Gene-level read counts from 3' poly(A)-primed RNA-seq of foregut, midgut, hindgut, slime gland and skin of *M. limosa* (one sample per tissue), used to identify gut-enriched mucins. The data sheet has 28,160 rows and 6 columns.

### Table S15. Transcription factor motif matches in the promoter of *M. limosa* MUCΩ.

Matches to JASPAR CORE vertebrates non-redundant motifs (FIMO, $q < 0.05$) in the predicted promoter of *M. limosa* MUCΩ. Start and Stop, position of the match within the scanned promoter sequence; Score, FIMO log-odds score; Q value, p-value corrected for multiple testing (Benjamini–Hochberg). The species and promoter columns of the original table (all *M. limosa* and MUCΩ) are omitted.

| Transcription factor | JASPAR ID | Start | Stop | Strand | Score | P value | Q value | Matched sequence |
|---|---|---|---|---|---|---|---|---|
| RREB1 | MA0073.2 | 2508 | 2526 | + | 14.18 | 1.80E-06 | 1.90E-03 | ACCCACTCACACACACTC |
| KLF9 | MA1107.3 | 536 | 546 | + | 11.02 | 4.87E-05 | 5.89E-03 | CCACACCCCT |
| FOS | MA1951.2 | 3347 | 3359 | - | 17.57 | 6.75E-07 | 6.21E-03 | TATGACGTCATA |
| ZSCAN4 | MA1155.1 | 323 | 337 | - | 2.69 | 6.42E-05 | 8.15E-03 | GACACATACTGTAT |
| ATF3 | MA0605.3 | 3349 | 3358 | + | 18.13 | 1.10E-06 | 8.29E-03 | TGACGTCAT |
| FOSL1::JUN | MA1129.1 | 3349 | 3358 | + | 16.06 | 1.10E-06 | 8.55E-03 | TGACGTCAT |
| FOSB::JUNB | MA1136.1 | 3349 | 3358 | + | 16.36 | 1.10E-06 | 8.55E-03 | TGACGTCAT |
| ATF7 | MA0834.2 | 3349 | 3358 | + | 18.66 | 1.10E-06 | 8.55E-03 | TGACGTCAT |
| FOS::JUN | MA1126.2 | 3349 | 3358 | + | 15.81 | 1.10E-06 | 8.55E-03 | TGACGTCAT |
| FOSL2::JUN | MA1131.2 | 3349 | 3358 | + | 16.88 | 1.10E-06 | 8.55E-03 | TGACGTCAT |
| FOSL2::JUNB | MA1139.2 | 3349 | 3358 | + | 17.29 | 1.10E-06 | 8.55E-03 | TGACGTCAT |
| FOSL2::JUND | MA1145.2 | 3349 | 3358 | + | 16.80 | 1.10E-06 | 8.55E-03 | TGACGTCAT |
| JUN::JUNB | MA1133.2 | 3348 | 3358 | + | 16.65 | 7.40E-07 | 8.78E-03 | ATGACGTCAT |
| JUNB | MA1140.3 | 3349 | 3359 | + | 17.60 | 1.01E-06 | 8.96E-03 | TGACGTCATA |
| JUND | MA0492.2 | 3083 | 3093 | + | 17.11 | 9.31E-07 | 1.15E-02 | ATGATGTCAT |
| FOSB::JUN | MA1127.1 | 3348 | 3358 | + | 16.30 | 1.59E-06 | 1.23E-02 | ATGACGTCAT |
| ZFP42 | MA1651.2 | 3322 | 3334 | + | 17.89 | 4.31E-07 | 1.33E-02 | AAGATGGCGCCC |
| Creb5 | MA0840.2 | 3349 | 3358 | + | 17.78 | 2.02E-06 | 1.53E-02 | TGACGTCAT |
| JDP2 | MA0656.2 | 3349 | 3358 | + | 18.32 | 2.02E-06 | 1.56E-02 | TGACGTCAT |
| ATF2 | MA1632.2 | 3349 | 3358 | + | 16.50 | 2.24E-06 | 1.70E-02 | TGACGTCAT |
| PRDM9 | MA1723.2 | 1174 | 1193 | + | 13.73 | 8.43E-06 | 2.00E-02 | AAGGGCAGGAAGGGAAAAG |
| JUN | MA0488.2 | 3084 | 3093 | + | 17.14 | 1.33E-06 | 2.74E-02 | TGATGTCAT |

#### Table S16. Sequences and species in the vertebrate secreted mucin phylogeny. (separate Excel file: Table_S16.xlsx)

Protein sequences used to construct the phylogeny of vertebrate secreted mucins (Fig. 4A), with their taxonomy, mucin family assignment and the basis for the assignment. The data sheet has 236 rows and 8 columns.

### Table S17. Proteins identified by LC–MS/MS in the mucus fraction of *E. stoutii* slime.

Proteins identified in the mucosal fraction of *E. stoutii* slime after sequential O-glycoprotease (ImpA) and trypsin digestion, by searching the predicted *E. stoutii* proteome (including the curated mucin sequences) with Byonic. Rank, protein rank values as reported by Byonic; |log prob|, absolute log probability of the protein identification; Best score, highest Byonic score of its peptide–spectrum matches; Spectra, number of assigned MS/MS spectra; Coverage, percentage of the protein sequence covered by identified peptides; Length, protein length in amino acids; Intensity, summed precursor ion intensity. ES1.0_021475_022120_merged is MUC19Φ. [Confirm: the search database lists this protein as 6,165 aa, whereas Table S9 gives 6,368 aa.]

| Rank | Protein | \|log prob\| | Best score | Spectra | Coverage (%) | Length (aa) | Intensity |
|---|---|---|---|---|---|---|---|
| 1 \| 1 | gnl\|WGS:ZZZZ\|ES1.0_013995-P1 uncharacterized protein ES1.0_013995 isoform 1-T1 | 655.53 | 1,411.6 | 290 | 77.4 | 1,440 | 1.41E+09 |
| 2 \| 2 | ES1.0_021475_022120_merged | 187.06 | 875.3 | 216 | 7.9 | 6,368 | 1.42E+09 |
| 3 \| 3 | gnl\|WGS:ZZZZ\|ES1.0_014117-P2 polyunsaturated fatty acid 5-lipoxygenase-like isoform 2-T2 | 159.75 | 928.8 | 88 | 39.1 | 680 | 5.62E+08 |
| 4 \| 4 | gnl\|WGS:ZZZZ\|ES1.0_018985-P1 nucleobindin-2-like isoform 1-T1 | 144.94 | 939.6 | 77 | 63.0 | 492 | 2.35E+08 |
| 5 \| 5 | gnl\|WGS:ZZZZ\|ES1.0_003786-P1 cartilage matrix protein-like isoform 1-T1 | 139.06 | 1,189.5 | 80 | 57.8 | 464 | 4.95E+08 |
| 6 \| 6 | gnl\|WGS:ZZZZ\|ES1.0_008055-P1 uncharacterized protein ES1.0_008055 isoform 1-T1 | 90.12 | 824.4 | 50 | 39.5 | 473 | 1.94E+08 |
| 7 \| 7 | gnl\|WGS:ZZZZ\|ES1.0_007269-P1 calpain small subunit 1-like | 88.88 | 944.5 | 42 | 50.5 | 216 | 2.42E+08 |
| 8 \| 8 | gnl\|WGS:ZZZZ\|ES1.0_008325-P1 polyunsaturated fatty acid 5-lipoxygenase-like | 86.28 | 958.2 | 41 | 20.7 | 676 | 2.41E+08 |
| 9 \| 9 | gnl\|WGS:ZZZZ\|ES1.0_016122-P1 annexin A5-like isoform 1-T1 | 78.29 | 1,016.4 | 31 | 49.6 | 341 | 2.27E+08 |
| 10 \| 10 | gnl\|WGS:ZZZZ\|ES1.0_001783-P2 galectin-4-like isoform 2-T2 | 75.61 | 1,087.1 | 37 | 35.4 | 333 | 2.69E+08 |
| 11 \| 11 | gnl\|WGS:ZZZZ\|ES1.0_002730-P1 calmodulin-1 | 72.63 | 1,044.7 | 45 | 85.2 | 149 | 5.43E+08 |
| 12 \| 12 | gnl\|WGS:ZZZZ\|ES1.0_004698-P1 actin, cytoplasmic 2 | 70.21 | 774.0 | 41 | 47.2 | 375 | 1.80E+08 |
| 13 \| 13 | gnl\|WGS:ZZZZ\|ES1.0_001055-P1 calpain-9-like | 68.09 | 958.1 | 38 | 32.3 | 643 | 1.43E+08 |
| 14 \| 14 | gnl\|WGS:ZZZZ\|ES1.0_018827-P1 heat shock protein 30-like | 66.99 | 902.8 | 34 | 57.4 | 197 | 1.43E+08 |
| 15 \| 15 | gnl\|WGS:ZZZZ\|ES1.0_011359-P1 uncharacterized protein ES1.0_011359 | 64.58 | 836.1 | 149 | 56.4 | 110 | 7.78E+08 |
| 16 \| 16 | gnl\|WGS:ZZZZ\|ES1.0_021815-P2 uncharacterized protein ES1.0_021815 isoform 2-T2 | 63.26 | 972.3 | 75 | 46.0 | 87 | 2.14E+08 |
| 17 \| 17 | gnl\|WGS:ZZZZ\|ES1.0_012172-P1 calretinin-like isoform 1-T1 | 56.59 | 910.3 | 47 | 55.2 | 261 | 2.05E+08 |
| 18 \| 18 | gnl\|WGS:ZZZZ\|ES1.0_014672-P1 uncharacterized protein ES1.0_014672 | 54.23 | 889.6 | 34 | 80.3 | 76 | 2.58E+08 |
| 19 \| 19 | gnl\|WGS:ZZZZ\|ES1.0_010251-P1 ubiquitin-ribosomal protein eS31 fusion protein | 49.81 | 793.9 | 27 | 46.8 | 156 | 8.02E+07 |
| 20 \| 20 | gnl\|WGS:ZZZZ\|ES1.0_022537-P1 polyunsaturated fatty acid 5-lipoxygenase-like | 41.23 | 1,223.6 | 23 | 13.4 | 680 | 9.07E+07 |
| 21 \| 21 | gnl\|WGS:ZZZZ\|ES1.0_015235-P1 uncharacterized protein ES1.0_015235 isoform 1-T1 | 36.08 | 797.0 | 11 | 9.3 | 1,515 | 3.18E+07 |
| 22 \| 22 | gnl\|WGS:ZZZZ\|ES1.0_014117-P1 polyunsaturated fatty acid 5-lipoxygenase-like isoform 1-T1 | 34.68 | 807.8 | 21 | 14.7 | 680 | 1.04E+08 |
| 23 \| 23 | gnl\|WGS:ZZZZ\|ES1.0_005280-P1 keratin, type II cytoskeletal 8-like | 28.45 | 690.2 | 34 | 29.1 | 502 | 1.50E+08 |
| 24 \| 24 | gnl\|WGS:ZZZZ\|ES1.0_008779-P1 chitinase-3-like protein 1 | 28.01 | 763.8 | 20 | 26.0 | 503 | 5.82E+07 |

| Rank | Protein | \|log prob\| | Best score | Spectra | Coverage (%) | Length (aa) | Intensity |
|---|---|---:|---:|---:|---:|---:|---:|
| 25 \| 25 | gnl\|WGS:ZZZZ\|ES1.0_010841-P1 ATP synthase F(0) complex subunit C2, mitochondrial-like | 27.59 | 819.8 | 266 | 27.3 | 139 | 2.83E+08 |
| 26 \| 26 | gnl\|WGS:ZZZZ\|ES1.0_019399-P1 uncharacterized protein ES1.0_019399 isoform 1-T1 | 26.69 | 948.9 | 14 | 32.7 | 101 | 4.11E+07 |
| 27 \| 27 | gnl\|WGS:ZZZZ\|ES1.0_023125-P1 keratin, type 1 cytoskeletal 11-like | 25.50 | 662.5 | 18 | 25.8 | 387 | 6.87E+07 |
| 28 \| 28 | gnl\|WGS:ZZZZ\|ES1.0_001141-P1 cystatin-B-like | 25.25 | 874.6 | 13 | 34.0 | 97 | 3.96E+07 |
| 29 \| 29 | gnl\|WGS:ZZZZ\|ES1.0_006783-P2 carbonic anhydrase 13-like isoform 2-T2 | 24.51 | 757.2 | 15 | 20.2 | 262 | 4.87E+07 |
| 30 \| 30 | gnl\|WGS:ZZZZ\|ES1.0_002472-P1 heat shock cognate 71 kDa protein | 24.30 | 567.7 | 22 | 19.9 | 644 | 1.55E+08 |
| 31 \| 31 | gnl\|WGS:ZZZZ\|ES1.0_003928-P1 profilin-1-like isoform 1-T1 | 20.69 | 627.2 | 7 | 32.1 | 134 | 3.35E+07 |
| 32 \| 32 | gnl\|WGS:ZZZZ\|ES1.0_011202-P1 calmodulin, striated muscle-like | 19.27 | 858.3 | 16 | 45.9 | 74 | 1.10E+08 |
| 33 \| 33 | gnl\|WGS:ZZZZ\|ES1.0_004559-P1 transgelin-like | 19.27 | 655.0 | 14 | 46.5 | 202 | 2.67E+07 |
| 34 \| 34 | gnl\|WGS:ZZZZ\|ES1.0_002328-P1 eukaryotic translation initiation factor 5A-1 isoform 1-T1 | 18.74 | 700.1 | 10 | 36.6 | 153 | 2.12E+07 |
| 35 \| 35 | gnl\|WGS:ZZZZ\|ES1.0_016203-P1 death-associated protein 1 homolog isoform 1-T1 | 17.06 | 534.8 | 10 | 61.1 | 108 | 2.22E+07 |
| 36 \| 36 | gnl\|WGS:ZZZZ\|ES1.0_003602-P1 acyl-CoA-binding protein-like | 16.79 | 1,003.7 | 8 | 45.3 | 86 | 4.20E+07 |
| 37 \| 37 | gnl\|WGS:ZZZZ\|ES1.0_017764-P1 tumor protein D53 homolog isoform 1-T1 | 16.63 | 698.2 | 8 | 25.0 | 196 | 1.05E+07 |
| 38 \| 38 | gnl\|WGS:ZZZZ\|ES1.0_001061-P1 calmodulin-1-like | 15.11 | 849.5 | 7 | 10.7 | 149 | 3.60E+07 |
| 39 \| 39 | gnl\|WGS:ZZZZ\|ES1.0_008512-P1 uncharacterized protein ES1.0_008512 | 14.97 | 830.5 | 6 | 13.0 | 253 | 3.73E+07 |
| 40 \| 40 | gnl\|WGS:ZZZZ\|ES1.0_017023-P1 keratin, type II cytoskeletal 8-like | 13.88 | 704.9 | 8 | 3.6 | 494 | 5.99E+07 |
| 41 \| 41 | gnl\|WGS:ZZZZ\|ES1.0_006244-P1 peptidyl-prolyl cis-trans isomerase FKBP1B-like | 12.42 | 764.5 | 6 | 32.4 | 108 | 3.87E+07 |
| 42 \| 42 | gnl\|WGS:ZZZZ\|ES1.0_002317-P1 synaptic vesicle membrane protein VAT-1 homolog | 12.08 | 631.3 | 10 | 11.8 | 424 | 3.29E+07 |
| 43 \| 43 | gnl\|WGS:ZZZZ\|ES1.0_008336-P1 polyunsaturated fatty acid 5-lipoxygenase-like | 11.99 | 582.1 | 4 | 4.8 | 662 | 9.23E+06 |
| 44 \| 44 | gnl\|WGS:ZZZZ\|ES1.0_016148-P1 glycine cleavage system H protein, mitochondrial-like, partial | 11.99 | 815.1 | 3 | 14.0 | 143 | 4.17E+06 |
| 45 \| 45 | gnl\|WGS:ZZZZ\|ES1.0_011806-P1 collagen alpha-3(VI) chain-like isoform 1-T1 | 11.85 | 595.6 | 7 | 2.5 | 2,182 | 1.27E+07 |
| 46 \| 46 | gnl\|WGS:ZZZZ\|ES1.0_000344-P1 anterior gradient protein 3-like, partial | 11.13 | 612.1 | 5 | 23.4 | 167 | 9.21E+06 |
| 47 \| 47 | gnl\|WGS:ZZZZ\|ES1.0_007725-P1 uncharacterized protein ES1.0_007725 isoform 1-T1 | 10.22 | 528.1 | 14 | 28.0 | 250 | 1.81E+07 |
| 48 \| 48 | gnl\|WGS:ZZZZ\|ES1.0_009182-P1 calcium-regulated heat stable protein 1-like isoform 1-T1 | 9.03 | 675.3 | 5 | 13.6 | 147 | 5.94E+06 |
| 49 \| 49 | gnl\|WGS:ZZZZ\|ES1.0_014969-P1 cysteine-rich protein 2-like | 8.81 | 678.0 | 7 | 30.3 | 208 | 2.25E+07 |
| 50 \| 50 | gnl\|WGS:ZZZZ\|ES1.0_023305-P1 dynein light chain LC6, flagellar outer arm-like isoform 1-T1 | 8.25 | 622.6 | 2 | 18.9 | 90 | 1.04E+07 |

<table>
<thead>
<tr><th>Rank</th><th>Protein</th><th>|log prob|</th><th>Best score</th><th>Spectra</th><th>Coverage (%)</th><th>Length (aa)</th><th>Intensity</th></tr>
</thead>
<tbody>
<tr><td>51 | 51</td><td>gnl|WGS:ZZZZ|ES1.0_014554-P1 LOW QUALITY PROTEIN: spectrin alpha chain, non-erythrocytic 1-like</td><td>7.89</td><td>428.2</td><td>9</td><td>3.1</td><td>2,477</td><td>8.78E+07</td></tr>
<tr><td>52 | 52</td><td>gnl|WGS:ZZZZ|ES1.0_005598-P2 keratin, type II cytoskeletal 8-like isoform 2-T2</td><td>7.83</td><td>496.3</td><td>6</td><td>12.3</td><td>398</td><td>3.94E+07</td></tr>
<tr><td>53 | 53</td><td>gnl|WGS:ZZZZ|ES1.0_010158-P1 uncharacterized protein ES1.0_010158 isoform 1-T1</td><td>7.27</td><td>570.9</td><td>5</td><td>1.2</td><td>3,221</td><td>7.21E+06</td></tr>
<tr><td>54 | 54</td><td>gnl|WGS:ZZZZ|ES1.0_013610-P1 caveolae-associated protein 1-like</td><td>6.86</td><td>537.9</td><td>8</td><td>13.8</td><td>507</td><td>1.36E+07</td></tr>
<tr><td>55 | 55</td><td>gnl|WGS:ZZZZ|ES1.0_008711-P1 uncharacterized protein ES1.0_008711</td><td>6.60</td><td>576.0</td><td>7</td><td>12.2</td><td>493</td><td>2.06E+07</td></tr>
<tr><td>56 | 56</td><td>gnl|WGS:ZZZZ|ES1.0_002330-P1 LOW QUALITY PROTEIN: thread biopolymer filament subunit gamma-like</td><td>6.58</td><td>462.7</td><td>7</td><td>7.8</td><td>652</td><td>1.08E+07</td></tr>
<tr><td>57 | 57</td><td>gnl|WGS:ZZZZ|ES1.0_002648-P1 aldehyde dehydrogenase, dimeric NADP-preferring-like isoform 1-T1</td><td>6.40</td><td>611.2</td><td>2</td><td>2.5</td><td>487</td><td>9.61E+06</td></tr>
<tr><td>58 | 58</td><td>gnl|WGS:ZZZZ|ES1.0_005864-P1 triosephosphate isomerase-like</td><td>6.28</td><td>577.5</td><td>2</td><td>6.0</td><td>248</td><td>8.02E+06</td></tr>
<tr><td>59 | 59</td><td>gnl|WGS:ZZZZ|ES1.0_017846-P1 myristoylated alanine-rich C-kinase substrate</td><td>6.27</td><td>586.4</td><td>3</td><td>15.8</td><td>291</td><td>2.60E+06</td></tr>
<tr><td>60 | 60</td><td>gnl|WGS:ZZZZ|ES1.0_018996-P1 A-kinase anchor protein 12-like isoform 1-T1</td><td>6.25</td><td>449.1</td><td>7</td><td>5.6</td><td>1,187</td><td>9.71E+06</td></tr>
<tr><td>61 | 61</td><td>gnl|WGS:ZZZZ|ES1.0_020576-P1 heterogeneous nuclear ribonucleoprotein A/B-like isoform 1-T1</td><td>6.11</td><td>525.3</td><td>2</td><td>6.3</td><td>367</td><td>7.39E+05</td></tr>
<tr><td>62 | 62</td><td>gnl|WGS:ZZZZ|ES1.0_005850-P1 histone H3.3A isoform 1-T1</td><td>6.07</td><td>635.6</td><td>6</td><td>13.2</td><td>136</td><td>1.30E+07</td></tr>
<tr><td>63 | 63</td><td>gnl|WGS:ZZZZ|ES1.0_005677-P1 superoxide dismutase [Cu-Zn]</td><td>5.94</td><td>496.7</td><td>3</td><td>16.8</td><td>155</td><td>1.31E+07</td></tr>
<tr><td>64 | 64</td><td>gnl|WGS:ZZZZ|ES1.0_013459-P1 uncharacterized protein ES1.0_013459</td><td>5.91</td><td>548.4</td><td>9</td><td>4.5</td><td>579</td><td>1.10E+07</td></tr>
<tr><td>65 | 65</td><td>gnl|WGS:ZZZZ|ES1.0_017631-P1 glia maturation factor beta-like</td><td>5.59</td><td>506.7</td><td>3</td><td>14.8</td><td>142</td><td>4.09E+06</td></tr>
<tr><td>66 | 66</td><td>gnl|WGS:ZZZZ|ES1.0_014120-P1 polyunsaturated fatty acid 5-lipoxygenase-like, partial</td><td>5.24</td><td>391.5</td><td>4</td><td>13.4</td><td>232</td><td>1.46E+07</td></tr>
</tbody>
</table>

### Table S18. Non-glycosylated mucin peptides identified by LC–MS/MS.

Peptides assigned to mucin sequences that carry no glycan modification. Position, residue number of the start of the peptide in the mucin sequence [confirm which mucin(s)]; Peptide, identified sequence with flanking residues (preceding.PEPTIDE.following), with modifications shown in brackets as the mass shift in Da; Modifications, variable modifications as residue number within the peptide (type / mass shift in Da); PEP 2D, two-dimensional posterior error probability reported by Byonic; Obs. m/z, observed precursor m/z; z, precursor charge; ppm error, precursor mass error; Calc. $[M+H]^+$, calculated peptide mass; Scan time, retention time of the MS/MS scan (min). The calculated mass column, labelled calc_MG in the original table, is the calculated $[M+H]^+$ mass.

| Position | Peptide | Modifications | PEP 2D | Obs. m/z | z | ppm error | Calc. $[M+H]^+$ | Scan time (min) |
| ---: | --- | --- | ---: | ---: | ---: | ---: | ---: | ---: |
| 34 | K.NEYTDFDISAKR.D | | 1.3E-10 | 486.9003 | 3 | 0.27 | 1458.686 | 35.657 |
| 34 | K.NEYTDFDISAK.R | | 1.5E-07 | 651.7955 | 2 | -0.86 | 1302.585 | 40.4969 |
| 72 | K.LDGDIISPPFNNK.G | | 1.1E-12 | 715.3696 | 2 | -0.17 | 1429.732 | 46.9767 |
| 137 | K.DLPLDNNIQMK.I | | 1.5E-07 | 650.8316 | 2 | -0.49 | 1300.657 | 44.0074 |
| 231 | R.EYESAINWR.T | | 7.6E-08 | 584.2753 | 2 | 0.35 | 1167.543 | 38.8565 |
| 457 | K.VYLHVPSK.F | | 6E-08 | 471.7747 | 2 | 1.48 | 942.541 | 27.7404 |
| 472 | G.LC[+57.02146]GNFNGQSR.D | | 6.2E-05 | 576.7646 | 2 | 0.4 | 1152.522 | 29.3875 |
| 472 | G.LC[+57.02146]GNFN[+0.98402]GQSR.D | N6(Deamidated / 0.984) | 0.00027 | 577.2560 | 2 | -0.66 | 1153.506 | 31.617 |
| 482 | R.DDFYSSQGILESTPAAFLASWQM[+15.99492]<br>LADC[+57.02146]PAIGVIEENPC[+57.02146]TYNVE.K | M23(Oxidation / 15.9949) | 0.0012 | 1206.5600 | 4 | 12.66 | 4825.163 | 102.229 |
| 588 | R.GTVIIGWR.Q | | 0.00017 | 451.2664 | 2 | 0.12 | 901.525 | 42.2475 |
| 668 | R.IVAYGASMSILGK.K | | 1.2E-13 | 655.3633 | 2 | 0.68 | 1309.718 | 48.0836 |
| 668 | R.IVAYGASMSILGKK.C | | 1.3E-08 | 479.9421 | 3 | -1.15 | 1437.813 | 41.1403 |
| 668 | R.IVAYGASM[+15.99492]SILGK.K | M8(Oxidation / 15.9949) | 0.00056 | 663.3640 | 2 | 5.56 | 1325.713 | 40.7944 |
| 672 | Y.GASMSILGK.K | | 0.0097 | 432.2365 | 2 | 0.24 | 863.466 | 33.1942 |
| 769 | R.NGILYAGGDTIK.V | | 2.6E-08 | 611.3272 | 2 | -0.21 | 1221.647 | 38.6066 |
| 769 | R.N[+0.98402]GILYAGGDTIK.V | N1(Deamidated / 0.984) | 1.4E-07 | 611.8193 | 2 | -0.06 | 1222.631 | 44.953 |
| 806 | K.MYGDGHYVTFDGHR.Y | | 1.9E-16 | 827.8570 | 2 | 0.01 | 1654.707 | 32.8491 |
| 806 | K.M[+15.99492]YGDGHYVTFDGHR.Y | M1(Oxidation / 15.9949) | 2.2E-12 | 835.8547 | 2 | 0.3 | 1670.702 | 30.3926 |
| 870 | K.KYNLEVQLK.D | | 9.7E-11 | 567.8292 | 2 | -0.54 | 1134.652 | 33.1645 |
| 871 | K.YNLEVQLK.D | | 2.1E-05 | 503.7814 | 2 | -1.24 | 1006.557 | 39.5796 |
| 871 | K.YNLEVQLKDGNYK.I | | 0.0096 | 528.6071 | 3 | 0.22 | 1583.806 | 37.7473 |
| 891 | K.TPTPNNLAVESVGLYR.V | | 1.3E-16 | 865.9573 | 2 | 0.09 | 1730.907 | 47.8257 |
| 891 | K.TPTPN[+0.98402]NLAVESVGLYR.V | N5(Deamidated / 0.984) | 5.9E-07 | 866.4488 | 2 | -0.5 | 1731.891 | 49.3636 |
| 955 | R.AGMPVTSALDFGN[+0.98402]SWK.M | N13(Deamidated / 0.984) | 1.3E-11 | 841.3997 | 2 | 1.84 | 1681.789 | 58.2412 |
| 955 | R.AGMPVTSALDFGNSWK.M | | 1.3E-11 | 840.9066 | 2 | 0.54 | 1680.805 | 56.7886 |

| Position | Peptide | Modifications | PEP 2D | Obs. m/z | z | ppm error | Calc. $[M+H]^+$ | Scan time (min) |
|---:|:---|:---|---:|---:|---:|---:|---:|---:|
| 955 | R.AGM[+15.99492]PVTSALDFGNSWK.M | M3(Oxidation / 15.9949) | 4.5E-08 | 848.9041 | 2 | 0.58 | 1696.800 | 56.9217 |
| 962 | S.ALDFGNSWK.M | | 0.0095 | 519.2562 | 2 | 0.05 | 1037.505 | 42.6427 |
| 992 | R.QVWAEKK.C | | 0.0012 | 444.7508 | 2 | 0.61 | 888.494 | 16.9242 |
| 1626 | K.PDAN[+0.98402]GEEYETFQAIEATGAHLC[+57.02146]APDQEINDIEC[+57.02146]HANAFPTIPFNK.I | N4(Deamidated / 0.984) | 4.4E-07 | 1682.4210 | 3 | 0.85 | 5046.247 | 77.024 |
| 2092 | H.ANAFPTIPFNK.I | | 1.6E-07 | 610.3270 | 2 | -0.21 | 1219.647 | 47.5309 |
| 2094 | N.AFPTIPFNK.I | | 0.0013 | 517.7868 | 2 | -0.6 | 1034.567 | 46.6754 |
| 2527 | V.C[+57.02146]TGEWTEWFDVSKPDAN[+0.98402]GEEYETFK.A | N17(Deamidated / 0.984) | 0.017 | 1009.7740 | 3 | 11.77 | 3026.267 | 56.4085 |
| 2574 | H.AKVFPTIPFNK.I | | 1.3E-06 | 631.3689 | 2 | 0.16 | 1261.730 | 41.9077 |
| 2576 | K.VFPTIPFNK.I | | 8.4E-06 | 531.8029 | 2 | 0.26 | 1062.598 | 47.8293 |
| 2576 | K.VFPTIPF.N | | 0.0042 | 410.7339 | 2 | 0.21 | 820.460 | 66.525 |
| 2610 | C.FNHEIR.V | | 0.015 | 408.2116 | 2 | 0.07 | 815.416 | 17.7788 |
| 5568 | N.GKEVSVIPK.F | | 0.00028 | 478.7925 | 2 | 0.22 | 956.577 | 23.2858 |
| 5679 | K.AMILSSGETR.F | | 6.4E-08 | 532.7739 | 2 | 0.05 | 1064.541 | 29.5333 |
| 5679 | K.AM[+15.99492]ILSSGETR.F | M2(Oxidation / 15.9949) | 0.0015 | 540.7711 | 2 | -0.43 | 1080.535 | 29.6238 |
| 5692 | K.NQEEILKMPFNEDGFVGFTK.N | | 1.7E-12 | 782.0502 | 3 | 0.06 | 2343.133 | 60.1017 |
| 5692 | K.NQEEILKM[+15.99492]PFNEDGFVGFTK.N | M8(Oxidation / 15.9949) | 8.7E-06 | 787.0471 | 3 | -0.31 | 2359.128 | 53.7774 |
| 5692 | K.NQEEILK.M | | 3.2E-05 | 437.2375 | 2 | 0.11 | 873.468 | 24.3838 |
| 5699 | K.MPFNEDGFVGFTKN[+0.98402]NAHYINIPEIK.A | N14(Deamidated / 0.984) | 3.4E-12 | 724.8549 | 4 | 0.11 | 2896.397 | 59.778 |
| 5699 | K.MPFNEDGFVGFTK.N | | 1.6E-09 | 744.8450 | 2 | -0.04 | 1488.683 | 53.9023 |
| 5701 | P.FNEDGFVGFTK.N | | 0.0022 | 630.7979 | 2 | -0.8 | 1260.590 | 45.8736 |
| 5702 | F.NEDGFVGFTK.N | | 0.0029 | 557.2643 | 2 | 0.19 | 1113.521 | 38.3798 |
| 5712 | K.NNAHYINIPEIK.A | | 1.1E-14 | 713.3777 | 2 | -0.26 | 1425.749 | 39.0197 |
| 5712 | K.N[+0.98402]NAHYINIPEIK.A | N1(Deamidated / 0.984) | 1.1E-12 | 713.8698 | 2 | -0.13 | 1426.733 | 44.621 |
| 5712 | K.NN[+0.98402]AHYINIPEIK.A | N2(Deamidated / 0.984) | 1.3E-12 | 713.8701 | 2 | 0.29 | 1426.733 | 43.3078 |
| 5712 | K.NNAHYIN[+0.98402]IPEIK.A | N7(Deamidated / 0.984) | 0.00027 | 476.2553 | 3 | 13.21 | 1426.733 | 39.5121 |
| 5724 | K.ASIMVMGK.S | | 3.1E-06 | 418.7223 | 2 | 0.56 | 836.437 | 31.877 |
| 5724 | K.ASIM[+15.99492]VMGK.S | M4(Oxidation / 15.9949) | 0.00023 | 426.7194 | 2 | -0.29 | 852.432 | 27.0078 |
| 5724 | K.ASIMVM[+15.99492]GK.S | M6(Oxidation / 15.9949) | 0.012 | 426.7200 | 2 | 1.12 | 852.432 | 23.8819 |
| 5766 | D.GSVEN[+0.98402]EDC[+57.02146]C[+57.02146]TNTAMDWLIPDGTK.A | N5(Deamidated / 0.984) | 7.9E-09 | 1307.5400 | 2 | -0.72 | 2614.074 | 66.6507 |

| Position | Peptide | Modifications | PEP 2D | Obs. m/z | z | ppm error | Calc. $[M+H]^+$ | Scan time (min) |
|---:|:---|:---|---:|---:|---:|---:|---:|---:|
| 5766 | D.GSVENEDC[+57.02146]C[+57.02146]<br>TNTAMDWLIPDGTK.A | | 1.2E-06 | 1306.5350 | 2 | -8.92 | 2613.090 | 65.9549 |

### Table S19. Neutral and sialylated mucin O-glycopeptides identified by LC–MS/MS. (separate Excel file: Table_S19.xlsx)

Glycopeptides from *E. stoutii* slime mucin carrying neutral or sialylated O-glycans, identified by LC–MS/MS after sequential O-glycoprotease (ImpA) and trypsin digestion (Byonic search). One row per peptide-spectrum match. The data sheet has 99 rows and 11 columns.

### Table S20. Sulfated mucin O-glycopeptides identified by LC–MS/MS.

Glycopeptides carrying sulfated O-glycans or sulfated residues. Columns are as defined in Table S18, with the addition of: Glycans, glycan composition (HexNAc, N-acetylhexosamine) followed by the sulfate mass shift (79.9569 Da, $SO_3$). Neutral and sialylated glycopeptides are listed in Table S19.

| Position | Peptide | Modifications | Glycans | PEP 2D | Obs. m/z | z | ppm error | Calc. $[M+H]^+$ | Scan time (min) |
| --- | --- | --- | --- | --- | --- | --- | --- | --- | --- |
| 2385 | P.TVPVPPT[+406.15875][+79.95690]LPPVP.T | T7(OGlycan / 486.1156) | HexNAc(2) 79.9569 | 5.4E-11 | 850.4207 | 2 | -0.36 | 1699.835 | 85.2647 |
| 1374 | P.T[+406.15875][+79.95690]VPVPPTLPPVP.T | T1(OGlycan / 486.1156) | HexNAc(2) 79.9569 | 2.9E-06 | 850.4208 | 2 | -0.24 | 1699.835 | 88.596 |
| 4158 | P.TIPVPPT[+406.15875][+79.95690]LPPVP.T | T7(OGlycan / 486.1156) | HexNAc(2) 79.9569 | 0.0002 | 857.4279 | 2 | -1.08 | 1713.850 | 89.0377 |
| 2898 | P.T[+79.95682]VPVPPT[+406.15875][+79.95690]LPPVP.T | T1(Sulfo / 79.9568); T7(OGlycan / 486.1156) | HexNAc(2) 79.9569 | 5.4E-10 | 890.3986 | 2 | -0.91 | 1779.792 | 84.0845 |
| 1471 | P.T[+406.15875][+79.95690]VPVPPT[+79.95682]LPPVP.T | T1(OGlycan / 486.1156); T7(Sulfo / 79.9568) | HexNAc(2) 79.9569 | 5.4E-09 | 890.3990 | 2 | -0.46 | 1779.792 | 87.3984 |
| 4310 | P.T[+406.15875][+79.95690]IPVPPT[+79.95682]LPPVP.T | T1(OGlycan / 486.1156); T7(Sulfo / 79.9568) | HexNAc(2) 79.9569 | 2.4E-06 | 897.4066 | 2 | -0.71 | 1793.807 | 89.9301 |
| 4614 | P.T[+79.95682]IPVPPT[+406.15875][+79.95690]LPPVP.T | T1(Sulfo / 79.9568); T7(OGlycan / 486.1156) | HexNAc(2) 79.9569 | 0.00027 | 897.4066 | 2 | -0.71 | 1793.807 | 89.9356 |
| 4665 | P.T[+406.15875][+79.95690]VPIPPT[+79.95682]LPPVP.T | T1(OGlycan / 486.1156); T7(Sulfo / 79.9568) | HexNAc(2) 79.9569 | 2.6E-07 | 897.4073 | 2 | 0.07 | 1793.807 | 88.8433 |
| 4665 | P.T[+79.95682]VPIPPT[+406.15875][+79.95690]LPPVP.T | T1(Sulfo / 79.9568); T7(OGlycan / 486.1156) | HexNAc(2) 79.9569 | 3.8E-05 | 897.4075 | 2 | 0.29 | 1793.807 | 87.678 |
